# Multicellular Programs Underlying Extended Neonatal Cardiac Regeneration Following Pressure Overload

**DOI:** 10.64898/2026.12.08.772149

**Authors:** Yasmin Hazime, Wan Shern Wong, Ehsan Razaghi, Filipa C. Simões, Tienush Rassaf, Mona Malek Mohammadi

## Abstract

The neonatal mouse heart possesses a transient regenerative capacity that is lost within the first postnatal week. We previously showed that pressure overload initiated at postnatal day 1 extends cardiomyocyte (CM) proliferation and regenerative competence. Here, single-nucleus RNA sequencing and trajectory analyses revealed a CM lineage progressing from quiescent CM toward a proliferative state, distinct from a maturation-associated lineage. Fibroblasts (FB) displayed dynamic remodeling, including an activated trajectory consistent with subsequent resolution toward a homeostatic state. Endothelial cells (EC) expanded proliferative programs and adopted chamber- and injury-specific vascular fates, while macrophages (Mac) retained resident, reparative phenotypes. Comparison with neonatal mouse and zebrafish myocardial infarction datasets demonstrated persistence of transcriptional programs characteristic of regenerative response across injuries and species. Cell–cell communication analysis identified EC-, FB-, and Mac-derived signals converging on proliferative CM. Together, our analyses identify multicellular responses associated with extended neonatal cardiac regeneration and conserved across injuries and species.

## Introduction

The adult mammalian heart has limited regenerative capacity, whereas the neonatal heart retains remarkable regenerative potential and plasticity, which are largely lost shortly after birth^1^. However, we recently demonstrated that pressure overload induced in mice at postnatal day 1 (P1) by neonatal pulmonary artery banding (nPAB) or transverse aortic constriction (nTAC) extends cardiac regenerative competence until at least P14^2–4^. This was evidenced by sustained cardiomyocyte (CM) proliferation, supported by histological analyses, CM number, ploidy, and nucleation assessments. Single-nucleus RNA sequencing (snRNA-seq) further revealed enrichment of a proliferative CM subpopulation in both ventricles, independent of the site of pressure overload^2^.

Despite these findings, the cellular origins and regulatory mechanisms underlying this prolonged regenerative response, particularly the contribution and response of non-CM populations, remain unclear. Here, we investigated CM trajectories underlying proliferative reprogramming and adaptive maturation, characterized fibroblast (FB), endothelial cell (EC), and macrophage (Mac) responses, and explored intercellular signaling potentially supporting CM proliferation. We further compared transcriptional responses to neonatal mouse pressure overload with regenerative programs following myocardial infarction (MI) in neonatal mice and zebrafish.

We identified two divergent CM lineages originating from quiescent CM: an overload-enriched lineage progressing toward a proliferative state and a second associated with physiological maturation and adaptive remodeling. FB exhibited transient activation followed by attenuation of remodeling programs, potentially contributing to limited fibrosis, while EC showed increased proliferative activity and distinct vascular adaptations towards lymphatic lineage in nTAC. Mac subpopulations remained predominantly resident-like, suggesting a regenerative immune environment. Intercellular communication analysis further identified candidate non-CM-derived signals potentially promoting CM proliferation along trajectory (Figure 1). Cross-injury and cross-species comparisons revealed partially shared transcriptional features. Together, these findings suggest that neonatal pressure overload extends cardiac regenerative competence through coordinated multicellular reprogramming and intercellular communication, involving transcriptional programs partially conserved across injuries and species.

**Figure 1.**
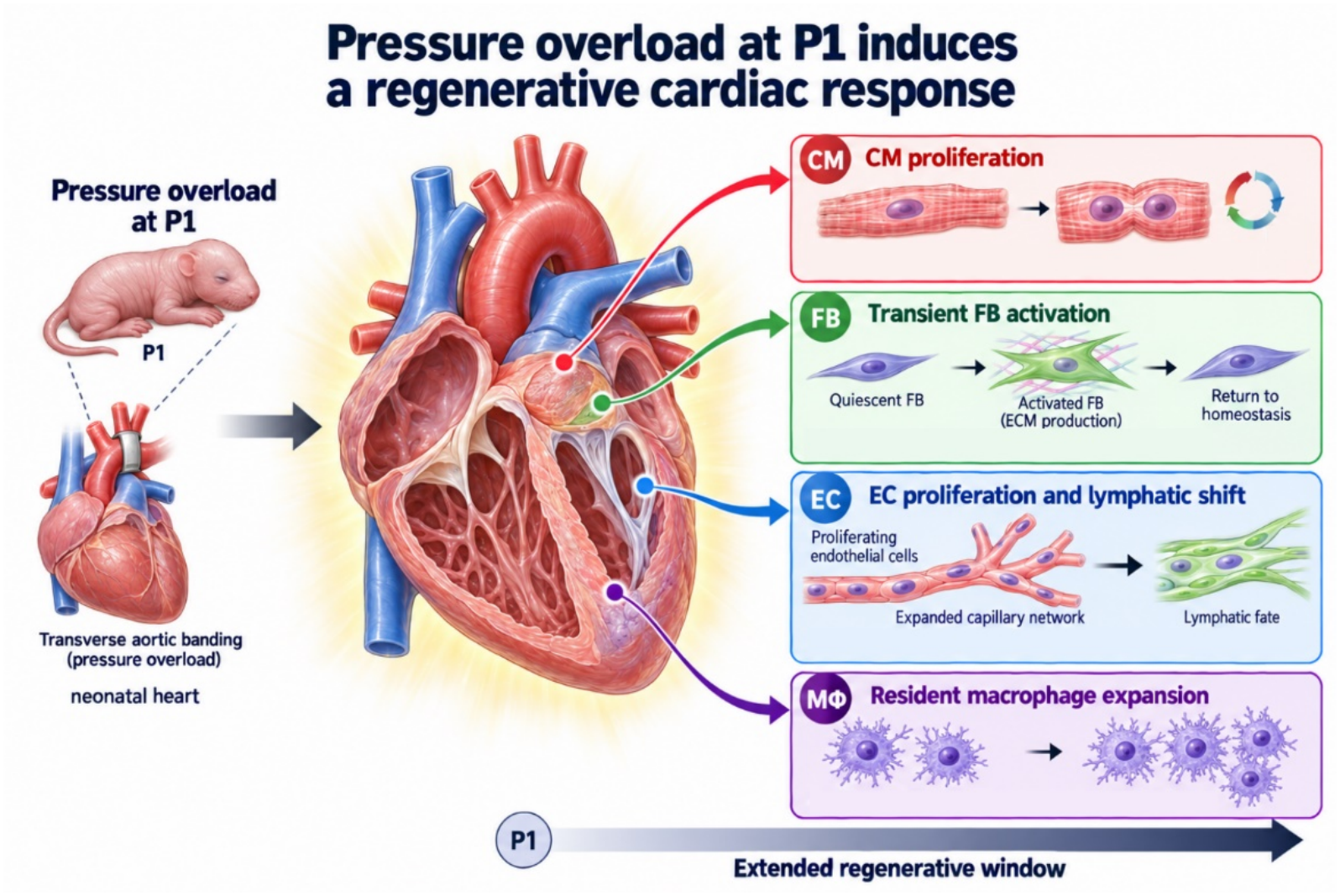
**Graphic abstract** showing distinct responses of each cardiac cell types to pressure overload in neonatal.

## Results

### Neonatal Pressure Overload Drives CM Toward a Regenerative Proliferative Trajectory Distinct from Physiological Maturation

To further investigate the mechanisms underlying neonatal cardiac regeneration and adaptive remodelling, we reanalysed our previously generated snRNA-seq dataset^2^, comprising 16 samples from three nTAC and three nPAB biological replicates (each pool of two hearts) and two control (Cntl) replicates (each poo of three hearts), including separately sequenced left (LV) and right ventricels (RV). We first performed trajectory analysis of CM subpopulations and identified two lineages originating from quiescent CM5 and diverging toward distinct transcriptional states (Figure 2A–C). Lineage 1 progressed toward proliferative CM2, with significantly advanced pseudotime (pt) in both the RV and the left LV following nTAC and nPAB (Figure 2D–F). In contrast, lineage 2 showed smaller shifts following pressure overload and was also prominent in controls, suggesting a physiological maturation program (Figure 2G–H).

**Figure 2.**
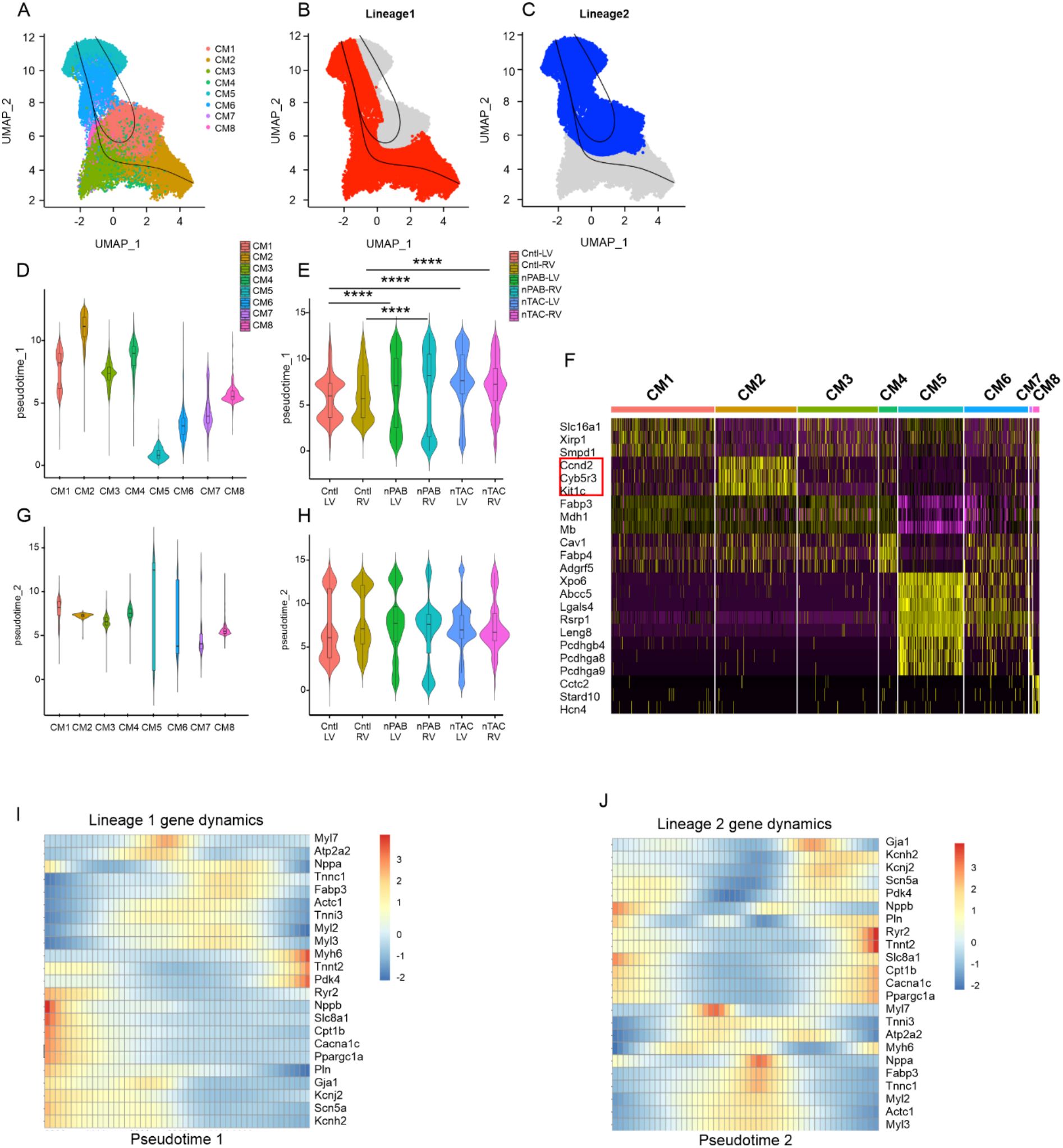
Pseudotime analysis reveals distinct regenerative and maturation lineages in CM. **A)** UMAP visualization of eight CM subpopulations (CM1–CM8) with inferred developmental lineages. **B, C)** Cells assigned to lineage 1 (B) and lineage 2 (C) highlighted on the CM UMAP. **D, E)** Distribution of pt along lineage 1 across CM subpopulations (D) and experimental groups and ventricles (E). **F)** Heatmap showing expression of representative marker genes across CM1–CM8. **G, H)** Distribution of pt along lineage 2 across CM subpopulations (G) and experimental groups and ventricles (H). **I)** Dynamic expression of selected genes along lineage 1, illustrating transient changes in contractile, electrophysiological and metabolic programs during progression toward the proliferative CM state. **J)** Dynamic expression of selected genes along lineage 2, reflecting transcriptional changes associated with CM maturation and adaptive remodeling. ****P < 0.0001.

Gene-expression dynamics revealed that lineage 1 involved early suppression of electrophysiological and metabolic genes (Kcnj2, Scn5a, Cpt1b, Ppargc1a), followed by activation of signalling regulators (Tlr2, Yap1, Stat3, Igf1r) and cell-cycle genes (Ccnd2, Cdk1, Mki67, Top2a). Late re-expression of contractile and metabolic genes (Myh6, Tnnt2, Pdk4) suggested restoration of CM identity following proliferative activation, consistent with a transient dedifferentiation–redifferentiation program associated with cardiac regeneration (Figure 2I; Supplementary Figure 1A–C). In contrast, lineage 2 exhibited transient expression of structural and hypertrophic genes (Nppa, Fabp3, Myl2, Actc1), followed by increased excitation–contraction coupling genes (Ryr2, Cacna1c, Pln), without substantial cell-cycle activation (Figure 2J; Supplementary Figure 1D-E). Together, these findings suggest that neonatal pressure overload promotes a regenerative CM lineage involving transient dedifferentiation and cell-cycle re-entry alongside a distinct physiological maturation and adaptive growth program.

### Neonatal Pressure Overload Sustains CM Transcriptional Programs Associated with Regenerative-Age MI

To assess whether neonatal pressure overload preserves regenerative transcriptional programs, we reanalysed published snRNA-seq data from P1 and P8 MI and sham hearts^5^. Regenerative signature genes (RSG) were defined as genes enriched in early neonatal sham CM that decline with maturation but are reactivated following P1 MI. These genes decreased between P2 and P11 yet were induced at days 1 and 3 following P1 MI (Supplementary Figure 2A–C).

Notably, RSG expression remained elevated at P14 in nTAC-LV compared with controls (Supplementary Figure 2D–E). Module scoring revealed increased RSG activity across CM subpopulations in both ventricles following nTAC and nPAB, with consistent enrichment across nTAC replicates (Supplementary Figure 2F–I). Within proliferative CM2, cycling CM exhibited higher RSG scores than non-cycling CM, while non-cycling CM2 also showed increased scores compared with controls (Supplementary Figure 2J–K). Similar patterns were observed for MI-responsive regenerative genes (Supplementary Figure 2L). Together, these findings indicate that neonatal pressure overload sustains regenerative transcriptional programs beyond the physiological regenerative window, consistent with our previous bulk RNA-seq findings^6^.

### Cross-Species Analysis Identifies Shared CM Transcriptional Programs Associated with Cardiac Regeneration

To investigate whether neonatal pressure overload activates CM transcriptional programs shared with regenerating species, we compared our mouse snRNA-seq dataset with a published zebrafish single cell (sc)RNA-seq database obtained at 3 and 7 days following cardiac cryoinjury^7^. We identified a zebrafish injury-associated transcriptional signature that was enriched in CM following cryoinjury compared with uninjured controls (Supplementary Figure 3A). We further identified 53 mouse orthologs of zebrafish genes consistently upregulated at both 3 and 7 days post injury (dpi), of which 21 were also upregulated following nTAC, including Fn1, Fstl1, Bhlhe40, Fos, Btg2, and Ccng1 (Supplementary Figure 3B).

Mapping the zebrafish-derived (Z-)RSG onto mouse CM revealed heterogeneous enrichment across subclusters, with quiescent CM5 consistently exhibiting the lowest scores across experimental conditions (Supplementary Figure 3C, D), consistent with its non-proliferative state. Although signature scores tended to be higher following nTAC compared with controls (Supplementary Figure 3E), enrichment varied across CM subpopulations, with heterogeneous changes following nTAC (Supplementary Figure 3F-G). However, no significant overall effect of nTAC on signature scores was detected (P = 0.916). Interestingly, within CM2, cycling CM consistently exhibited higher zebrafish-derived signature scores than noncycling CM2 cells across all three nTAC biological replicates (Supplementary Figure 3H-I). Together, these findings indicate partial conservation of injury-associated CM transcriptional programs between zebrafish and neonatal mice, with preferential representation of zebrafish-derived signatures in cycling CM following neonatal pressure overload.

### Neonatal FB Undergo Transient Activation and Return Toward a Homeostatic State Following Pressure Overload

FB subclustering identified seven subpopulations with distinct distributions across conditions (Figure 3A–B). Pressure overload markedly expanded homeostatic, matrix-maintaining FB2 while reducing activated FB4 and intermediate ECM-producing FB5. Rare FB1 and FB7 populations were detected only in pressure-overloaded hearts (Figure 3C). Marker analysis further distinguished FB4 as an activated matrix-remodelling state, FB5 as an intermediate stress-responsive state, and FB1, FB3, FB6, and FB7 as less abundant transitional or specialized subpopulations (Figure 3D).

**Figure 3.**
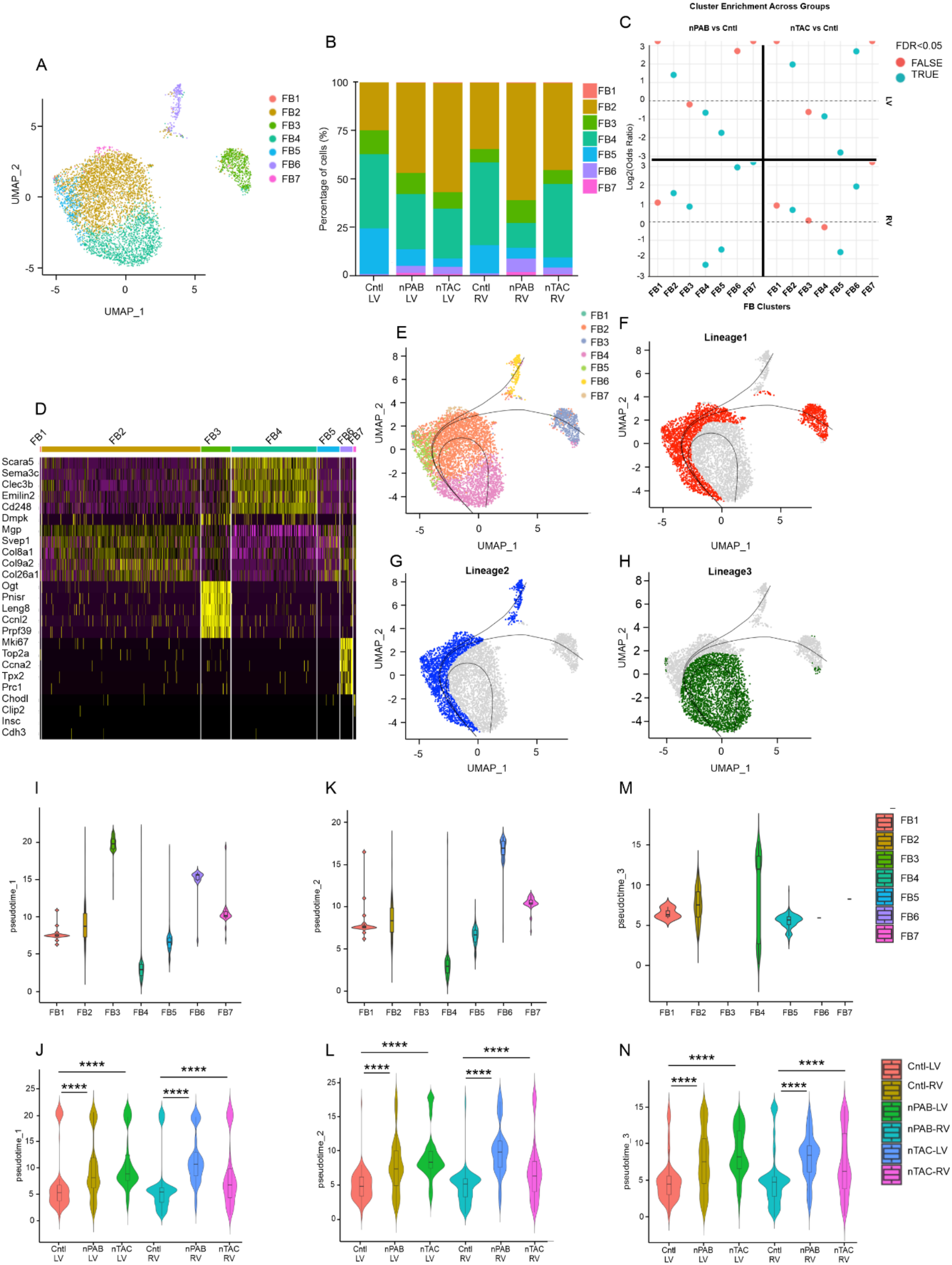
FB heterogeneity and trajectory analysis reveal reversible activation after neonatal pressure overload. **A)** UMAP visualization of seven FB subpopulations (FB1–FB7). **B)** Relative abundance of FB subpopulations across control, nPAB and nTAC hearts in the LV and RV. **C)** Enrichment of individual FB subpopulations in nPAB and nTAC compared with the corresponding controls, shown as log2 odds ratios for LV and RV. **D)** Heatmap of representative marker genes defining FB1–FB7. **E)** Inferred FB lineages overlaid on the UMAP embedding. **F–H)** Cells assigned to FB lineages 1–3, respectively, highlighted on the UMAP. **I, K, M)** Distribution of pt across FB subpopulations along lineages 1, 2 and 3, respectively. **J, L, N)** Pt distributions across experimental groups and ventricles for lineages 1, 2 and 3, respectively. ****P < 0.0001.

Trajectory analysis identified three FB lineages originating from a shared central population comprising FB2 and FB4 (Figure 3E–H). Lineage 1 progressed toward FB3, with pressure-overloaded cells, particularly following nTAC, enriched at later pt (Figure 3I–J). Lineage 2 terminated in FB6 and contained cells from all conditions throughout pt (Figure 3K–L). Lineage 3 formed a recurrent trajectory originating and terminating in FB4, with pressure-overloaded cells preferentially occupying later states (Figure 3M–N).

Gene-expression dynamics revealed distinct remodelling programs. Lineage 1 showed progressive ECM activation (Col3a1, Col5a2, Sulf1, Il1r1), whereas lineage 2 exhibited adaptive remodelling and cell-state plasticity (Mcm3, Terf1, Rev1, Fhl2). Notably, lineage 3 displayed transient induction of inflammatory and ECM-associated genes (Il1r1, Ecrg4, Col3a1, Sulf1), followed by attenuation and later expression of Pi15 and Rdh10, suggesting resolution toward a more homeostatic state (Supplementary Figure 4A–C). Early-, mid-, and late-pt regulatory genes were also identified (Supplementary Figure 4D–G). Similar trajectories across conditions suggest that pressure overload alters the timing and magnitude of existing FB-state transitions, while progression toward homeostasis along lineage 3 may help explain the absence of fibrosis following pressure overload.

### Neonatal Pressure Overload Preserves FB Transcriptional Programs Associated with Regenerative-Age MI

To assess conservation of regenerative FB programs, we reanalysed a published scRNA-seq dataset^8^ from P1 and P8 MI and sham hearts. Subclustering identified resident, inflammatory, proliferative, and ECM-remodelling FB states (Supplementary Figure 4H). Cthrc1-expressing activated FB expanded following both P1 and P8 MI, indicating that FB activation is not restricted to regenerative-age injury (Supplementary Figure 4I).

Projection of P1 MI-associated RSG onto our P14 pressure-overload dataset revealed heterogeneous enrichment across conditions and FB subpopulations (Supplementary Figure 4J, Supplementary Figure 5A-B). FB4 showed increased signature activity following nTAC, particularly in the LV, and following nPAB, especially in the RV. FB2 exhibited more modest, chamber-dependent responses (Supplementary Figure 5C). Together, these findings demonstrate partial conservation of regenerative-age MI-associated FB programs following neonatal pressure overload, with responses dependent on FB state, injury model, and ventricular compartment.

### Cross-Species Comparison Reveals Shared FB Injury-Response Programs Between Zebrafish and Neonatal Mice

To investigate whether neonatal pressure overload induces FB transcriptional programs shared with regenerating species, we compared our mouse snRNA-seq dataset with a published zebrafish FB scRNA-seq database obtained at 3 and 7 days after cardiac cryoinjury^7^. Reclustering identified five FB subpopulations, but due to contamination 2 clusters (2 and 4) were removed (Supplementary Figure 5D-E). Their relative proportions differed between uninjured and injured zebrafish hearts, including a transient enrichment of FB state 3 at 3 dpi (Supplementary Figure 5F).

We next identified zebrafish FB RSG consistently upregulated at both injury time points and mapped their mouse orthologs onto our neonatal pressure-overload dataset. Z-RSG scores varied across mouse FB subpopulations, with increased scores in several subpopulations following pressure overload, particularly in nTAC-LV (Supplementary Figure 5G-H). Notably, FB2–FB5 exhibited higher mean Z-RSG scores following nTAC-LV than in corresponding controls, whereas changes following nPAB were generally less pronounced and more heterogeneous. Together, these findings suggest that neonatal pressure overload activates FB transcriptional programs overlapping with those induced during zebrafish cardiac injury, indicating partial conservation of FB injury-response mechanisms across species.

### Neonatal Pressure Overload Expands Proliferative EC and Redirects their Trajectories Toward Chamber- and Injury-Specific Vascular Fates

EC subclustering identified eight subpopulations, including capillary/angiogenic EC1 (Cxcl12, Kdr, Cd36, and Sparcl1), proliferative EC3 (Ccna2, Kif11, Prc1, Anln, Rrm2, Nusap1, and Birc5), lymphatic EC6 (Ccl21a, Lyve1, Mmrn1, Reln, Mfsd4a), arterial EC7(Gja5, Sema3g, and Jag1), and Nrg1-high EC8 (Figure 4A; Supplementary Figure 6A). Differential-abundance analysis revealed enrichment of EC1 and EC3 following both nPAB and nTAC, indicating shared angiogenic and proliferative responses. However, nPAB-LV preferentially expanded Nrg1-high EC8, whereas nTAC-LV increased lymphatic EC6 and reduced EC4, EC5, and EC7 (Figure 4B–C).

**Figure 4.**
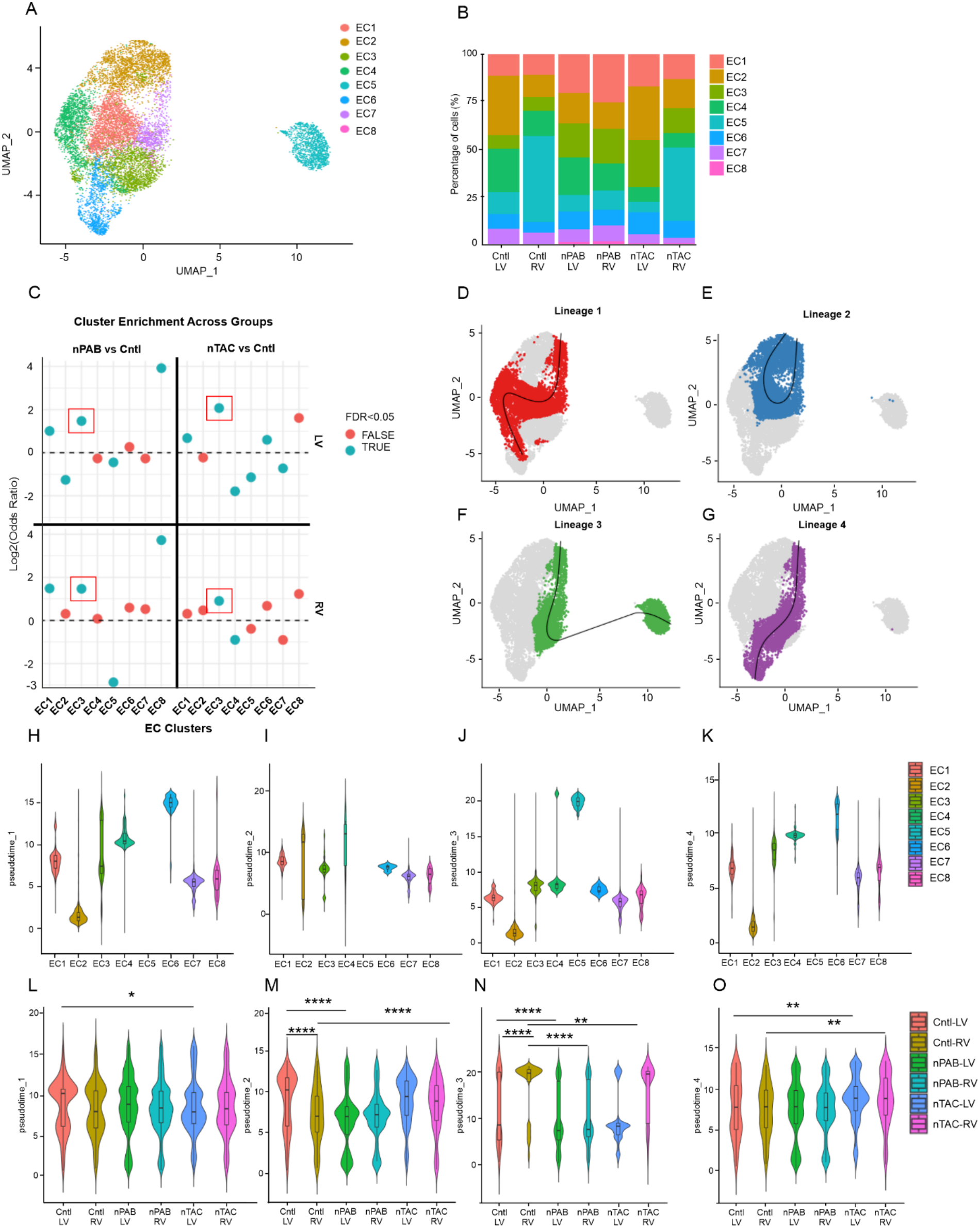
EC heterogeneity and trajectory analysis reveal pressure overload-associated proliferative states. **A)** UMAP visualization of eight EC subpopulations (EC1–EC8). **B)** Relative abundance of EC subpopulations across control, nPAB and nTAC hearts in the LV and RV. **C)** Enrichment of individual EC subpopulations in nPAB and nTAC compared with the corresponding controls, shown as log2 odds ratios; significantly enriched populations are indicated by FDR < 0.05. **D–G)** Inferred EC lineages 1–4 overlaid on the UMAP embedding. **H–K)** Distribution of pt across EC subpopulations along lineage 1–4, respectively. **L–O)** Pseudotime distributions across experimental groups and ventricles for lineages 1–4, respectively. *P < 0.05, **P < 0.01, ****P < 0.0001.

Trajectory analysis identified four EC lineages: lineage 1 progressed through angiogenic EC1 toward EC6, lineage 2 represented a recurrent remodeling trajectory, lineage 3 connected proliferative EC3 to EC5 (Npr3, Cytl1, Plvap, and Nrg1), and lineage 4 progressed from EC2 toward lymphatic EC6 (Figure 4D–K; Supplementary Figure 6B–E). Following nTAC, progression along lineages 1 and 3 decreased in the LV, whereas lymphatic lineage 4 increased (Figure 4L–O). In the RV, nTAC enhanced lineages 2 and 4 while reducing lineage 3. Following nPAB, lineage 3 progression was selectively reduced in the RV (Figure 4L–O).

Whole-population differential-expression analysis supported these findings, revealing loss of baseline chamber-specific EC programs and acquisition of injury-dependent states. nTAC induced inflammatory and antigen-presentation signatures, whereas nPAB favored remodeling-associated programs (Supplementary Figure 6F–G). Together, these findings indicate that neonatal pressure overload promotes EC proliferation while redirecting EC differentiation toward chamber- and injury-specific vascular states, particularly lymphatic remodeling following nTAC, potentially supporting fluid clearance, immune trafficking, and tissue repair^9^.

### Neonatal Pressure Overload Induces EC Transcriptional Programs Overlapping with Regenerative-Age MI

To assess whether neonatal pressure overload activates EC programs associated with regenerative-age MI, we reanalysed a published scRNA-seq dataset^8^, identifying nine EC clusters, including Nrg1-expressing, Selp/Vwf-expressing, and lymphatic populations (Supplementary Figure 7A–B). Cluster abundance varied with age and injury, with Nrg1-high EC5 enriched following P1 MI but showing smaller changes after P8 MI (Supplementary Figure 7C).

Comparison of P1 and P8 sham hearts revealed greater EC proliferative activity at P1 and identified 21 RSG also enriched following P1 MI relative to P8 MI. Projection onto our P14 pressure-overload dataset revealed heterogeneous enrichment, highest in EC3 and EC5 (Supplementary Figure 7D–E). Differential-expression analysis demonstrated partial concordance with P1 MI responses, particularly in EC3, EC5, and EC6 (Supplementary Figure 6F–I). EC3 showed increased expression of Postn, Mdk, Limd2, P3h1, and Emilin1 following nTAC-LV, while EC5 and EC6 exhibited overlapping matrix-remodelling responses, particularly in the LV. Responses following nPAB were partially conserved but more heterogeneous across ventricles. Notably, Postn, Mmp2, and Loxl2 emerged as recurrently regulated genes shared with regenerative-age MI. Together, these findings indicate that neonatal pressure overload partially preserves EC transcriptional programs associated with regenerative-age MI.

### Cross-Species Comparison Identifies Shared EC Injury-Response Programs Between Zebrafish and Neonatal Mice

To investigate whether neonatal pressure overload induces EC transcriptional programs shared with regenerating species, we compared our mouse snRNA-seq dataset with a published zebrafish scRNA-seq database obtained at 3 and 7 dpi^7^. Reclustering identified three zebrafish EC subpopulations, comprising vascular, angiogenic and lymphatic EC states (Supplementary Figure 8A, B). Their relative abundance changed following injury, with expansion of the vascular population at 3 dpi and a progressive increase in the lymphatic population at 7 dpi (Supplementary Figure 8C).

We next identified EC Z-RSG consistently upregulated at both injury time points and mapped their mouse orthologs onto our neonatal pressure-overload dataset. The resulting Z-RSG showed heterogeneous expression across mouse EC subpopulations, with relatively higher scores in EC5 and detectable enrichment in EC3, EC6 and EC8 (Supplementary Figure 8D). Gene-level analysis revealed condition-dependent regulation of selected Z-RSG, including Fn1, Igfbp5, Fndc3b, Notch1 and Col1a1, across mouse EC3 and EC5 following nTAC and nPAB (Supplementary Figure 8E, F). However, comparison of differential-expression responses between species revealed variable concordance across EC subpopulations and experimental conditions (Supplementary Figure 8G). Together, these findings suggest that neonatal pressure overload engages EC transcriptional programs that partially overlap with those induced during zebrafish cardiac regeneration, highlighting conserved features of EC injury responses alongside substantial context-dependent transcriptional differences.

### Macrophage Subclustering Reveals Predominantly Resident Subpopulations with Distinct Inflammatory, Innate-Sensing, and Proliferative States Following Pressure Overload

Unsupervised subclustering identified eight Mac subpopulations (Mac1–Mac8) with distinct distributions across conditions (Figure 5A–C). Marker analysis identified Mac4 as a Ccr2⁺ inflammatory monocyte-like population (Ccr2, S100a8, S100a9), selectively enriched in nPAB-RV and excluded from trajectory analysis. Mac7 exhibited a resident reparative signature (Folr2, Timd4, Lyve1, Cd163), whereas Mac6 expressed innate-sensing and inflammasome-associated genes (Nlrc4, Naip6, Oas2). Mac8 represented proliferating Mac (Mki67, Top2a, Prc1). Mac1–Mac3 displayed resident-like states, progressing from lipid-handling Mac1 (Lpl, Apoe) through intermediate Mac2 to mature phagocytic Mac3 (C1qa–c, Apoe). Mac5 was characterized by RNA-processing and transcriptional-regulatory genes, suggesting a transitional state (Figure 5D). Trajectory analysis revealed a shared Mac1–Mac2–Mac3 backbone diverging toward four terminal states: resident reparative Mac7, innate-sensing Mac6, transitional Mac5, and proliferative Mac8 (Figure 5E–L). Notably, both ventricles following nTAC showed significantly advanced progression along lineage 4 toward proliferative Mac8, suggesting a shift toward enhanced resident Mac proliferation (Figure 5M-P).

**Figure 5.**
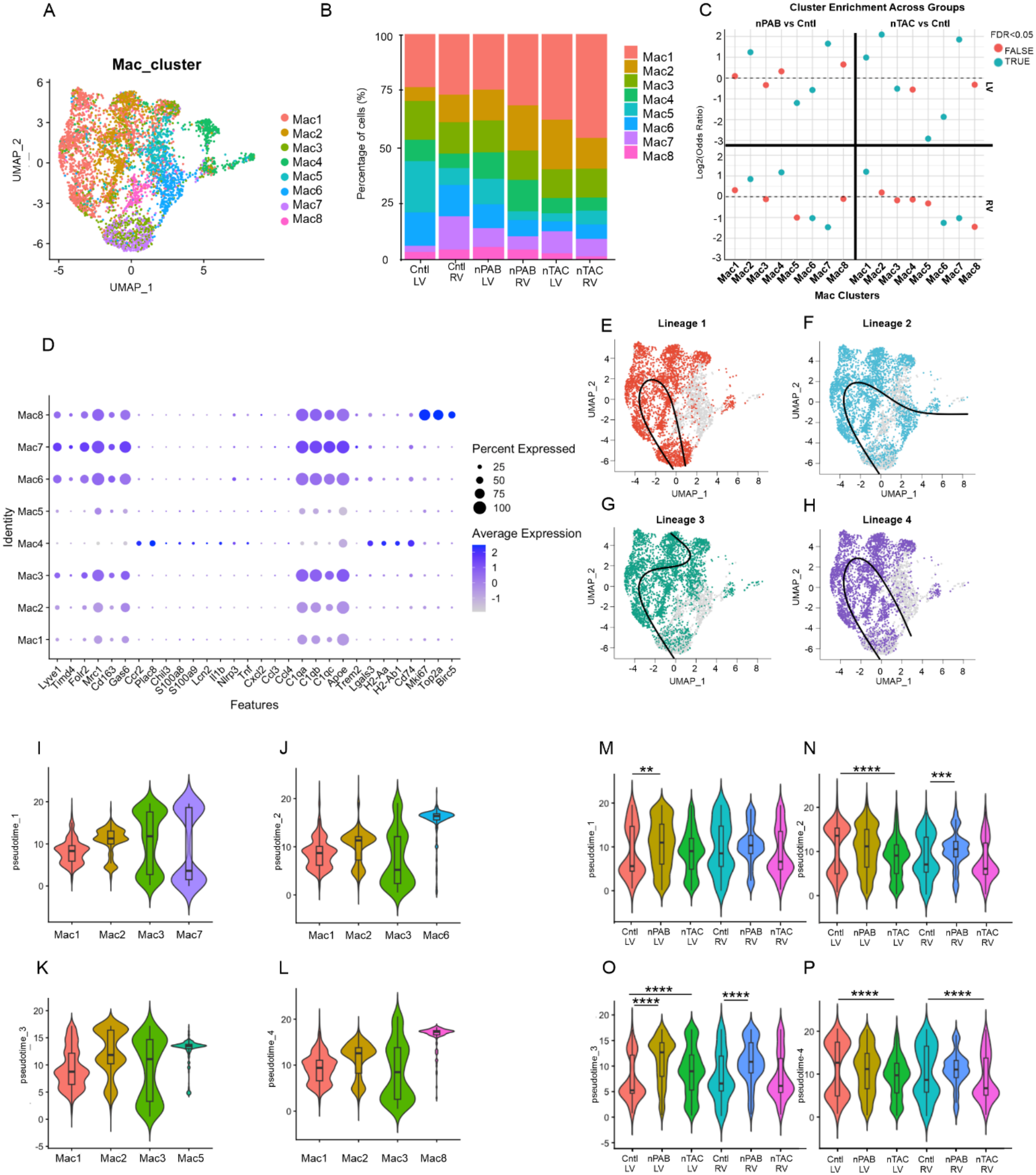
Mac heterogeneity and trajectory analysis after neonatal pressure overload. **A)** UMAP visualization of eight Mac subpopulations (Mac1–Mac8). **B)** Relative abundance of Mac subpopulations across control, nPAB and nTAC hearts in the LV and RV. **C)** Enrichment of individual Mac subpopulations in nPAB and nTAC compared with the corresponding controls, shown as log2 odds ratios; significantly enriched populations are indicated by FDR < 0.05. **D)** Dot plot showing expression of representative Mac marker genes across Mac1–Mac8; dot size indicates the percentage of cells expressing each gene and color intensity indicates average expression. **E-H)** Inferred Mac lineages 1–4 overlaid on the UMAP embedding. **I-L)** Pt distributions across Mac subpopulations along lineages 1–4, showing progression from Mac1 through Mac2 and Mac3 toward Mac7, Mac6, Mac5 or Mac8, respectively. **M-P)** Pt distributions across experimental groups and ventricles for each trajectory. **P < 0.01, ***P < 0.001, ****P < 0.0001.

### Neonatal Pressure Overload Induces Mac-State-Specific Transcriptional Responses Overlapping with MI

To assess transcriptional similarities between Mac in neonatal MI and pressure overload, we identified MI-responsive Mac RSG^8^ (Supplementary Figure 9A–B). Projection onto the P14 pressure-overload dataset revealed heterogeneous enrichment across Mac subpopulations and ventricular compartments (Supplementary Figure 9C–D). Gene-level analysis showed increased expression of antigen-presentation genes (H2-Aa, H2-Ab1, and Cd74) and selected inflammatory or remodelling-associated genes (Plac8, Lgals3, and Spp1) in specific Mac subpopulations, whereas Arg1 decreased in RV Mac4 (Supplementary Figure 9E). Together, these findings indicate partial conservation of MI-associated transcriptional responses following neonatal pressure overload, dependent on Mac state, injury model, and ventricular compartment.

### Cross-Species Analysis Identifies Shared Mac Transcriptional Programs Associated with Cardiac Injury and Regeneration

To investigate whether Mac responses induced by neonatal pressure overload share transcriptional features with those associated with cardiac regeneration across species, we performed a comparative analysis using a published scRNA-seq dataset of zebrafish cardiac Mac following cryoinjury⁷. Z-RSG were identified within individual zebrafish Mac populations by comparing regenerative conditions with sham-operated and homeostatic controls. These signatures were mapped to mouse orthologs and evaluated across the eight Mac subpopulations identified in our neonatal pressure-overload dataset.

Cross-species module-score analysis revealed heterogeneous enrichment of Z-RSG across mouse Mac subpopulations, depending on Mac identity, injury model, and ventricular location (Supplementary Figure 10A). Several zebrafish-derived programs associated with inflammatory activation, antigen presentation, phagolysosomal activity, and tissue remodelling exhibited increased scores in specific mouse Mac populations following neonatal pressure overload. Notably, Mac4, a Ccr2-positive inflammatory monocyte-like population, showed increased scores for multiple Z-RSG, particularly in the RV following nPAB. Similarly, Mac5 and Mac6 exhibited increased enrichment of several regeneration-associated programs, especially in the LV following nTAC. Other Mac populations displayed more selective or variable responses, indicating that these shared transcriptional features were not uniformly distributed across the Mac compartment.

Gene-level comparisons further revealed shared regulation of selected Mac Z-RSG between regenerating zebrafish hearts and neonatal mouse hearts subjected to pressure overload (Supplementary Figure 10B). These included genes involved in inflammatory signalling, cellular stress responses, extracellular matrix remodelling, and phagocytic functions. However, the magnitude and direction of individual gene responses varied across Mac populations and experimental conditions, suggesting partial rather than complete transcriptional conservation. Expression analysis of selected immune associated genes further highlighted heterogeneity across mouse Mac subpopulations (Supplementary Figure 10C). Together, these findings indicate that neonatal pressure overload engages Mac transcriptional programs sharing features with those activated during zebrafish cardiac regeneration, highlighting potentially conserved components of the injury response and identifying candidate pathways for further investigation.

### EC-, FB-, and Mac-to-CM Crosstalk Is Associated with CM Progression Toward a Regenerative and Proliferative State

To identify non-CM signals potentially associated with CM proliferation, we performed NicheNet analysis using EC, FB, and Mac as sender populations and lineage 1 CM as receivers. Ligands were prioritized based on their expression in sender subpopulations, receptor availability in CM, and predicted regulation of the CM5-to-CM2 transcriptional transition. This identified distinct EC-, FB-, and Mac-derived ligand–receptor interactions potentially supporting CM proliferation (Figure 6A–B). Receptor expression across CM subpopulations, particularly CM2, confirmed their potential responsiveness to these signals (Figure 6C–D). Integrating ligand activity, sender-specific expression, and receptor availability identified prioritized interactions involving angiocrine and matrix-associated signals such as Col4a1 and Tgfb2 from EC, matrix- and growth-factor-related cues from FB, and inflammatory and trophic signals such as Tgfb1 from Mac (Figure 6E). Together, these findings suggest that coordinated paracrine signalling from multiple non-CM populations may support the transition toward proliferative CM2.

**Figure 6.**
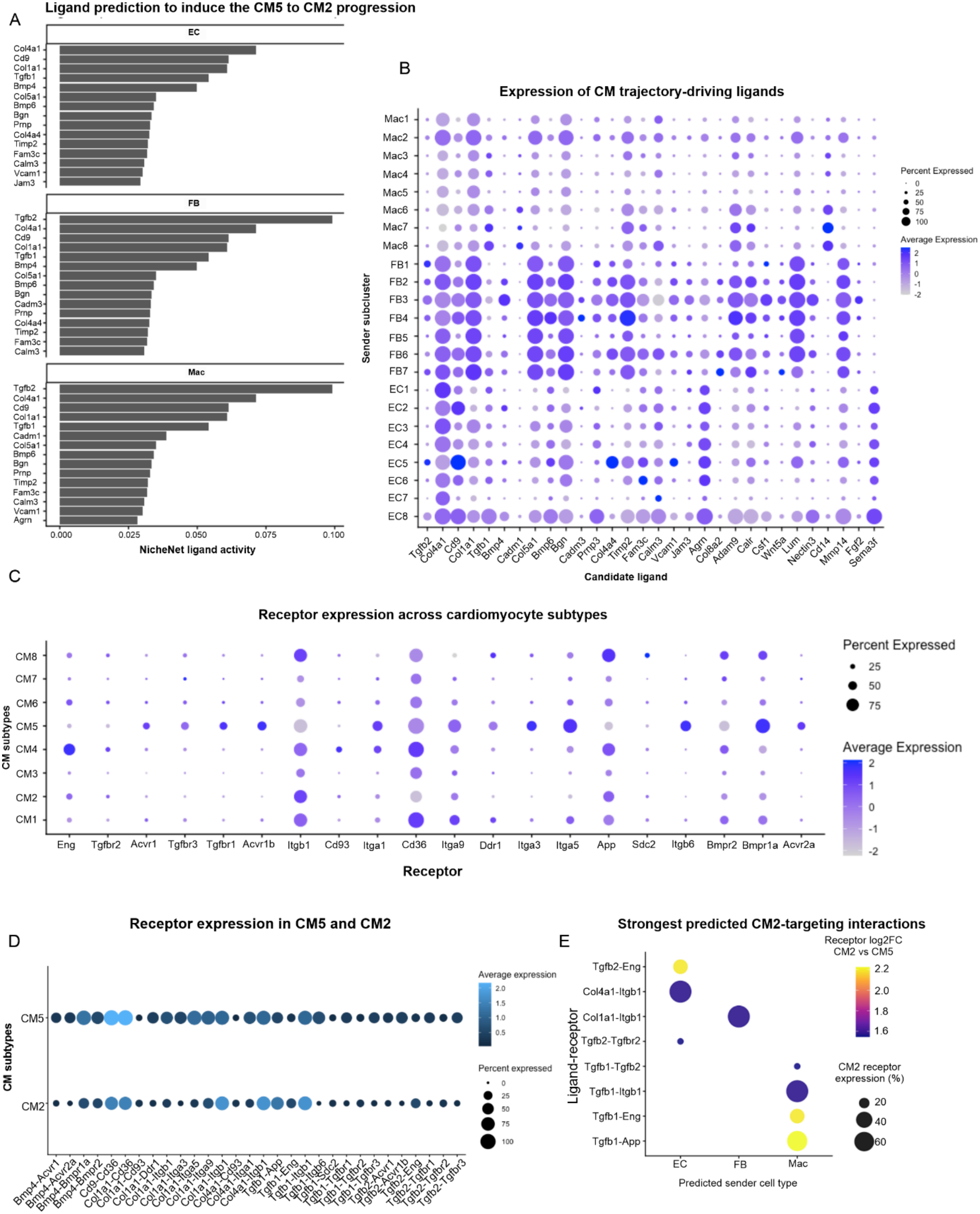
NicheNet analysis identifies non-CM signals associated with the regenerative CM trajectory. **A)** Top ligands predicted by NicheNet to have the potential to promote the transition from CM5 toward the proliferative CM2 state, stratified by EC, FB and Mac, and ranked by ligand activity. **B)** Expression of candidate trajectory-driving ligands across EC, FB and Mac subpopulations. Dot size indicates the percentage of cells expressing each ligand and color intensity indicates average expression. **C)** Expression of corresponding receptors across CM subpopulations CM1–CM8. **D)** Expression of prioritized ligand–receptor pairs in CM5 and the regenerative CM2 population. **E)** Strongest predicted interactions targeting CM2, with sender cell type assigned according to ligand activity and sender-specific expression. Dot size represents receptor expression in CM2 and color indicates receptor log2 fold change in CM2 relative to CM5.

## Discussion

This study provides a comprehensive view of how CM and non-CM populations coordinate neonatal cardiac adaptation to pressure overload. Integrating cellular trajectories, intercellular communication, and regenerative gene signatures conserved across injury models and species, we identify pressure overload as a multicellular reprogramming stimulus that extends regenerative competence beyond the physiological postnatal window.

Our analysis identified two divergent CM lineages originating from the quiescent CM5 subpopulation. Lineage 1, enriched in both ventricles following nTAC and nPAB, progressed toward proliferative CM2, consistent with our previous observation of increased CM proliferation at P14^2–4^. This transition involved transient suppression of electrophysiological and metabolic genes, activation of growth-regulatory pathways (Tlr2, Yap1, Stat3, and Igf1r), and subsequent cell-cycle re-entry. This is in line with our recent study showing Tlr2 plays a key role in CM survival and proliferation in response to injury^6^. Restoration of contractile and metabolic programs at later pt suggests a potentially reversible dedifferentiation process. In contrast, lineage 2, also present in controls, reflected physiological maturation and adaptive hypertrophy with limited cell-cycle activation. Although previous studies suggest a trade-off between CM proliferation and contractility^10,11^, these parallel trajectories suggest how the neonatal heart supports regeneration alongside continued maturation, preserving cardiac function despite increased CM proliferation.

FB trajectories revealed that limited neonatal fibrosis in the neonatal heart following pressure overload may reflect transient rather than absent activation. While two trajectories showed progressive extracellular matrix remodelling, a third exhibited activation followed by attenuation, resembling the reversible FB responses observed during zebrafish heart regeneration^12^ rather than persistent fibrotic activation in adults^13^. Expansion of homeostatic FB2 and reductions in activated FB4/FB5 under several pressure overload further suggest adaptive remodelling. However, direct transitions toward quiescence require lineage-tracing validation.

EC responses were more chamber- and injury-specific. Both nTAC and nPAB expanded angiogenic EC1 and proliferative EC3 populations, indicating a shared vascular adaptation. However, nPAB-LV favoured Nrg1-high EC8, potentially supporting CM survival and proliferation through angiocrine signalling, whereas nTAC-LV promoted lymphatic EC6 expansion and differentiation, resembling MI-associated responses^9^. Reduced progression toward certain differentiated EC states despite increased proliferation suggests independent regulation of EC growth and fate specification. These findings are in line with previous studies and highlight EC plasticity and chamber-specific adaptation and their role in cardiac regeneration in the neonatal heart^9,14,15^.

Mac subpopulations remained predominantly resident- or embryonic-like, suggesting preservation of an immune environment favourable to regeneration. Unlike adult pressure overload, which promotes inflammatory monocyte recruitment and maladaptive remodeling^16^, neonatal pressure overload induced limited monocyte-like responses, primarily in the RV following nPAB. This suggests that local ventricular environments shape distinct immune adaptations and highlights the role of embryonic derived Mac in cardiac regeneration^17^.

Comparison with neonatal mouse MI datasets revealed overlapping transcriptional responses across distinct cardiac injury models, with more homogenous response in CM, suggesting that common cellular programs may contribute to extended neonatal cardiac repair and regeneration upon pressure overload. In particular, EC subpopulations activated following neonatal pressure overload shared transcriptional features with proliferative and angiogenic EC states identified after regenerative neonatal MI, indicating that vascular growth and remodeling represent common components of the neonatal injury response. Similarly, Mac subpopulations exhibited partial correspondence with MI-associated transcriptional states involved in inflammation, phagocytosis and tissue remodeling, highlighting the potential importance of immune-mediated signaling in shaping the regenerative microenvironment. Notably, these similarities were heterogeneous and dependent on cellular identity and injury context, suggesting that distinct cardiac injuries engage overlapping but nonidentical molecular pathways.

Cross-species comparison with regenerating zebrafish cryoinjured hearts revealed partial conservation of injury-associated transcriptional programs across CM, FB, EC and Mac following neonatal pressure overload. Despite limited global transcriptional concordance, shared CM gene-expression responses were identified, with Z-RSG preferentially enriched in cycling CM2 cells, suggesting that selected molecular programs associated with cardiac regeneration are retained in proliferative neonatal mouse CMs. Similarly, FB exhibited increased Z-RSG scores, particularly following nTAC in the LV, indicating shared transcriptional features potentially involved in tissue remodelling. EC and Mac displayed more heterogeneous responses, with partial conservation of programs associated with vascular remodelling, inflammation, phagocytic activity and tissue repair, depending on cellular identity and injury context. Together, these findings suggest that neonatal pressure overload engages elements of evolutionarily shared cardiac injury-response programs across multiple cell populations. However, the incomplete and context-dependent transcriptional overlap indicates that these programs are not uniformly conserved and may reflect shared adaptive or reparative mechanisms rather than regeneration-specific processes. Further functional studies are required to determine whether these conserved transcriptional features contribute directly to the prolonged regenerative capacity of the neonatal heart.

NicheNet analysis identified potential candidate ligand–receptor interactions linking specialized FB, EC, and Mac populations to CM along the regenerative CM5-to-CM2 trajectory. Among these factors, TGFβ1 and TGFβ2 regulate CM proliferation during development and injury repair, partly through crosstalk with the Hippo–YAP/TAZ signaling axis^18^. These findings suggest that matrix-derived, angiocrine, inflammatory, and trophic signals collectively establish a permissive environment for CM proliferation, consistent with previous neonatal MI mouse studies^8^. Importantly, regenerative responses in both ventricles despite unilateral pressure overload suggest that interventricular crosstalk extends these signals beyond the directly affected chamber^2^.

Several limitations warrant consideration. Trajectory inference cannot establish lineage relationships, cell proportions may be influenced by nuclear capture efficiency, and rare cell populations require spatial and functional validation. Furthermore, NicheNet predicts potential interactions without demonstrating causality. Longitudinal lineage tracing and functional perturbation studies are therefore needed to confirm the proposed mechanisms. Future comparisons with the response of non-regenerative hearts to pressure overload may help identify mechanisms specifically associated with cardiac regeneration.

Together, our findings suggest that neonatal pressure overload extends regenerative competence through coordinated partially conserved multicellular reprogramming rather than CM-intrinsic mechanisms alone. Parallel CM proliferation and maturation, transient FB activation, EC plasticity, and resident-like Mac responses may collectively sustain regeneration while limiting fibrosis and preserving cardiac function. Understanding these coordinated mechanisms could inform strategies to restore regenerative capacity in the adult heart.

## Methods

In the present study, we performed an in-depth analysis of previously published snRNA-seq dataset^2^ comprising 16 samples from three nTAC and three nPAB biological replicates (each pool of two hearts) and two control (Cntl) replicates (each pool of three hearts), including separately sequenced LV and RV. No new snRNA-seq experiments were generated.

### SnRNA-sequencing dataset

The snRNA-seq dataset analysed in the present study was previously generated, published and deposited as part of our study investigating ventricular crosstalk and regenerative responses following neonatal pressure overload^2^. The experimental procedures, including nTAC, nPAB, tissue collection, nuclei isolation, library preparation, sequencing, initial quality control and primary cell-type annotation, have therefore been described previously.

Briefly, neonatal mice underwent P1/P0 nTAC or nPAB to induce predominantly LV or RV pressure overload, respectively, with corresponding control animals. Hearts were collected at P14, and LV and RV samples were sequenced separately by snRNA-seq. The original study demonstrated that neonatal pressure overload at P1 maintained CM proliferative activity at P14 and induced regenerative responses in both the directly and indirectly affected ventricles. In the present study, we performed an in-depth secondary analysis of this previously published snRNA-seq dataset, focusing on cell-state heterogeneity, trajectory inference, pt-dependent transcriptional programs, cross-injury comparisons of CM and non-CM and intercellular signalling with particular focus of secreted factors from non-CM that drives CM lineage 1.

### Reanalysis and preprocessing of the published snRNA-seq dataset

The previously generated expression matrices and associated metadata (GSE312674 and GSE312675) were imported into R and analysed using Seurat. Ambient RNA contamination had been corrected using SoupX, and predicted doublets were removed using DoubletFinder as part of the preprocessing workflow. Quality-control metrics included RNA counts, number of detected genes, mitochondrial transcript content and library complexity. For the present study, major cardiac cell populations were independently subsetted from the published dataset and subjected to additional dimensionality reduction, reclustering and marker-gene analysis. CM, FB, EC and Mac were analysed separately to resolve transcriptionally distinct subpopulations that were not investigated in detail in the original publication.

### CM reanalysis

As previously reported ^2^ CM nuclei were independently reprocessed and reclustered, resulting in eight transcriptionally distinct CM populations (CM1–CM8). Cluster identities were determined based on differentially expressed top marker genes and associated biological programs. CM2 represented the major proliferative/regenerative population, whereas CM5 showed a comparatively quiescent phenotype and occupied the inferred origin of the major CM trajectories^2^.

### FB, EC and Mac analysis

Although FB, EC, and Mac populations were not analysed in our previous study, the whole-heart snRNA-seq dataset was publicly deposited^2^. In the present study, we independently subsetted these cell populations and subjected each to dimensionality reduction, graph-based clustering, and marker-gene analysis to characterize their transcriptional heterogeneity.

Seven FB subpopulations (FB1–FB7), eight EC subpopulations (EC1–EC8) and eight major Mac subpopulations (Mac1–Mac8) were identified for downstream analysis. Functional annotation was based on established lineage markers and cluster-specific transcriptional programs, including extracellular-matrix remodelling, proliferation, angiogenesis, lymphatic identity, inflammatory activation and tissue-resident Mac signatures.

### Trajectory and pseudotime analysis

Trajectory inference was performed separately for CM, FB, EC and Mac using Slingshot. Seurat objects were converted to SingleCellExperiment objects, and UMAP embeddings together with cluster identities were used for lineage inference. Lineage-specific pt and lineage weights were extracted for individual nuclei and used to compare trajectory progression across control, nTAC and nPAB groups in the LV and RV.

### Pseudotime-dependent gene-expression analysis

Genes dynamically regulated along individual trajectories were identified using tradeSeq. Negative-binomial generalized additive models were fitted to raw counts as a function of Slingshot-derived pt and lineage weights using fitGAM with six knots. Genes significantly associated with pt were identified using associationTest. Smoothed expression profiles were generated using predictSmooth and used to characterize early, intermediate and late transcriptional programs along each lineage.

### Differential abundance analysis

The relative abundance of each subpopulation was calculated within individual experimental groups and ventricular compartments. Enrichment or depletion of individual clusters following nTAC or nPAB was assessed relative to the corresponding ventricular controls and expressed as log2 odds ratios. Multiple-testing correction was performed using the Benjamini–Hochberg method, with FDR <0.05 considered significant.

### Neonatal regenerative CM signature

To determine whether P14 pressure-overloaded CM retained transcriptional programs characteristic of the regenerative neonatal heart, we reanalysed the previously published neonatal MI snRNA-seq dataset^5^. Genes enriched in early neonatal sham CM relative to older postnatal sham CM were first identified to define transcriptional programs normally lost during maturation. Separately, genes induced following P1 MI at both 1 and 3 dpi were identified. Genes that were both enriched in early neonatal CM and induced during regenerative-age MI were combined to generate a neonatal regenerative signature.

Signature activity was quantified in individual cells using Seurat AddModuleScore, which calculates the mean expression of the signature genes relative to matched control genes of similar expression abundance. Scores were subsequently compared across CM subpopulations, experimental conditions, ventricular compartments and cycling versus non-cycling CM2 cells.

### Cross-injury analysis of non-CM populations

To determine whether non-CM responses following neonatal pressure overload recapitulated transcriptional programs observed during regenerative-age MI, we reanalysed the neonatal MI scRNA-seq dataset^8^. FB, EC and Mac populations were independently reclustered and annotated. MI-induced transcriptional responses at P1 were compared with those observed at P8, separately at 1 and 3 days after injury, to identify candidate regenerative-age-biased gene programs. These gene sets were subsequently projected onto the corresponding FB, EC and Mac populations in the P14 pressure-overload dataset using module scoring and gene-level differential-expression analyses.

### Cross-species comparison of cardiac transcriptional programs

To investigate the conservation of cardiac injury-associated transcriptional programs, we compared our neonatal mouse pressure-overload snRNA-seq dataset with independent zebrafish scRNA-seq datasets obtained following cardiac cryoinjury^7^. Zebrafish CM, FB, EC and Mac were analyzed using Seurat. Following normalization, identification of 3,000 variable genes and principal component analysis, FB and EC were reclustered at a resolution of 0.1 using the first five and ten principal components, respectively. Non-FB contaminants were excluded from the FB analysis based on marker expression.

Differential expression analysis was performed using Seurat’s ‘FindMarkers’ function, comparing zebrafish CM, FB and EC at 3 and 7 dpi with uninjured controls (minimum expression fraction = 0.05; log2FC threshold = 0). For Mac, differential expression was assessed within annotated populations by comparing regenerative conditions with sham-operated and homeostatic controls. Injury-associated signatures were defined by consistent upregulation at both zebrafish injury time points (log2FC > 0.25 for CMs and FBs; > 0.5 for ECs). CM signatures additionally required adjusted P < 0.05, whereas FB signatures required detection in at least 10% of FB and preferential expression relative to Macs and EC. EC candidates were required to be upregulated in at least two EC populations. For Mac, genes upregulated in regenerative conditions relative to both sham and homeostatic controls (log2FC > 0.25; detection ≥ 10%) were retained, including genes also positively regulated in sham versus homeostatic conditions.

Zebrafish genes were mapped to mouse orthologs using ‘orthogene’, retaining non-one-to-one orthologous relationships. The resulting signatures were evaluated across mouse CM1– CM8, FB1–FB7, EC1–EC8 and Mac1–Mac8 populations using Seurat’s ‘AddModuleScore’ function. Restricted gene sets were additionally examined for FB (top 20 candidates), EC (top 20 candidates) and Mac (immune-associated genes). Mean module scores were calculated for each cell population and experimental condition, and changes following nTAC or nPAB were determined relative to the corresponding ventricular controls.

For CM, shared differentially expressed genes were identified using adjusted P < 0.05, |log2FC| > 0.25 and concordant regulation in both species. Global transcriptional concordance was assessed by Spearman correlation. Replicate-level CM signature scores were compared using linear mixed-effects models, with experimental condition, CM subpopulation and their interaction as fixed effects and biological replicate as a random intercept. Cluster-specific comparisons used Wilcoxon tests with Benjamini–Hochberg correction. Cycling CM2 cells were identified by expression of at least two canonical cell-cycle genes (Birc5, Cdk1, Ccna2, Ccnb2, Top2a, Aurkb and Ube2c), and signature scores were compared with noncycling CM2 cells within individual hearts.

For FB, EC and Mac, cross-species gene-level comparisons were performed by calculating differential expression within mouse subpopulations following nTAC or nPAB relative to ventricle-matched controls and comparing the resulting log2 fold changes with zebrafish injury-associated responses. Gene-expression patterns, module scores and cross-species transcriptional responses were visualized using dot plots, violin plots and heatmaps.

### NicheNet analysis

To identify candidate non-CM-derived signals that may regulate progression of CMs along the regenerative trajectory, intercellular communication analysis was performed using NicheNet. EC, FB and Mac populations were defined as potential sender populations, whereas CM assigned to trajectory 1 were defined as receiver cells. The analysis specifically focused on the inferred transition from the relatively quiescent CM5 state toward the proliferative CM2 state. Candidate ligands were restricted to those expressed in individual sender-cell subpopulations and whose cognate receptors were detected in trajectory-associated CM. Ligands were ranked according to their predicted capacity to regulate the transcriptional program associated with the CM5-to-CM2 transition. Ligand activity, sender-cell expression and receptor availability in recipient CMs were integrated to prioritize candidate ligand–receptor interactions.

## Declaration

## Ethics approval and consent to participate

Not applicable

## Consent for publication

Not applicable

## Availability of data and materials

The snRNA-seq dataset analysed in this study was previously generated, published and deposited in association with Ebach *et al.*, *Circulation* (2026)^2^. The corresponding accession numbers are GSE312674 and GSE312675. No new snRNA-seq dataset was generated for the present study.

Publicly available neonatal mouse MI datasets used for comparative analyses were obtained from the studies by Cui *et al.*^5^ and Wang *et al.*^8^ with accession numbers GSE130699 and GSE153480 respectively. Zebrafish scRNA-seq was obtained from Razaghi *et al*^7^ with accession numbers GSE316360, GSE316465 and GSE316357.

## Competing interests

The authors declare that they have no competing interests

## Funding

This work was supported by German Heart Research Foundation (F/16/22) and German Research Foundation (DFG, 588136543) to MMM, BHF Research Fellowship FS/IBSRF/21/25088 to FCS and DPAG and Trinity College Oxford Whitehead Scholarship to ER.

## Authors’ Contributions

YH, WW, ER and MMM performed the analyses. FS, TR, and MMM provided scientific input and critical feedback on the study and manuscript. MMM wrote the manuscript.

## Acknowledgments

We thank Prof. Jurgen Schrader (Department of Molecular Cardiology, Medical Faculty and University Hospital Düsseldorf, Heinrich Heine University Düsseldorf, Düsseldorf, Germany) for his valuable insights and constructive feedback on the manuscript.

---

**Supplementary Figure 1.**
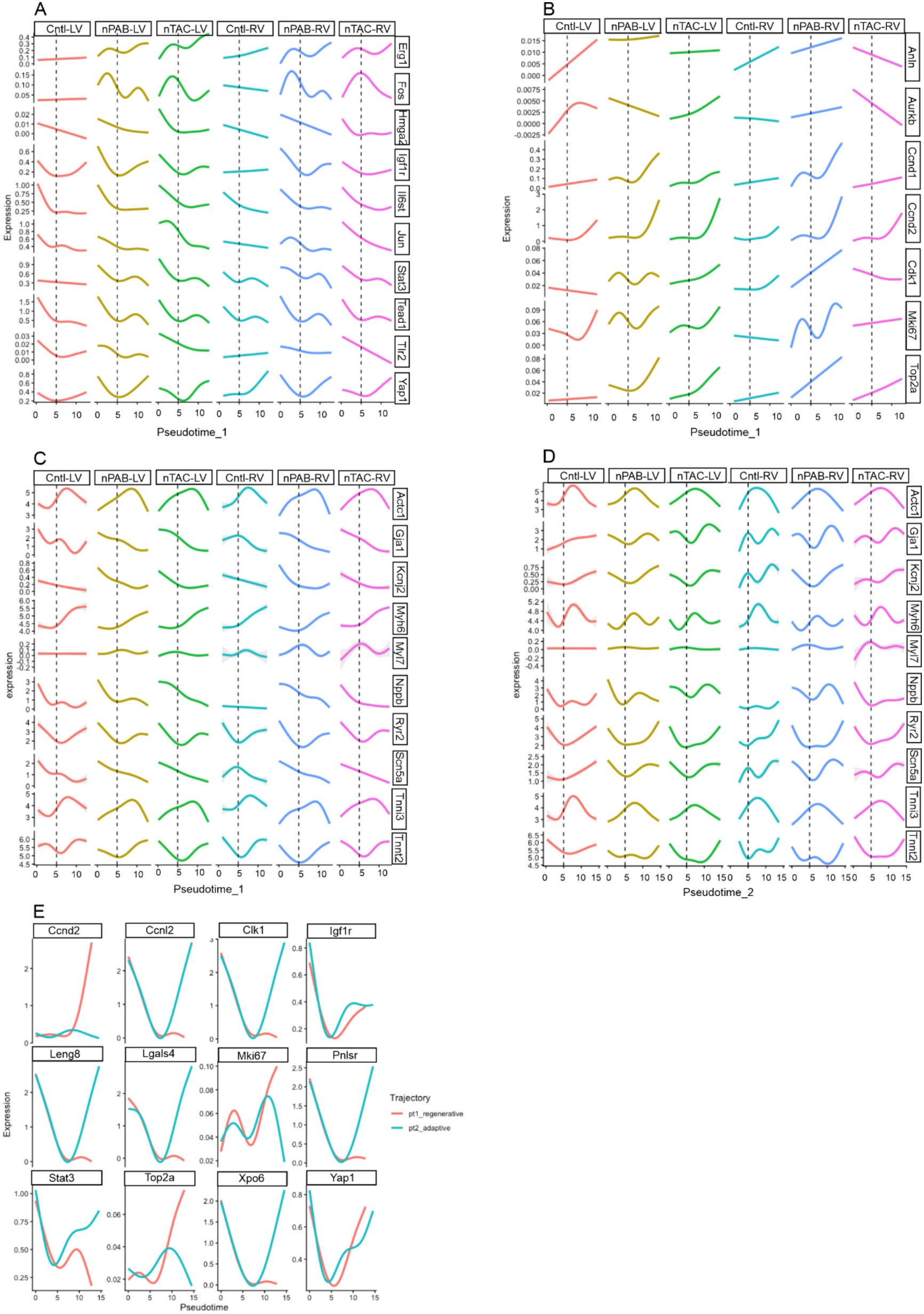
Gene-expression dynamics along regenerative and adaptive CM trajectories. **A, B)** Expression dynamics of selected regulatory (A) and cell-cycle-associated (B) genes along CM lineage 1 across control, nPAB and nTAC groups in the LV and RV. Dashed lines indicate the relative transition point along pt. **C, D)** Expression dynamics of selected CM structural, metabolic and maturation-associated genes along lineage 1 (C) and lineage 2 (D) across experimental groups and ventricles. **E)** Direct comparison of selected gene-expression dynamics between the regenerative lineage 1 and adaptive/maturation lineage 2, highlighting distinct regulation of cell-cycle, signaling and CM-state genes.

**Supplementary Figure 2.**
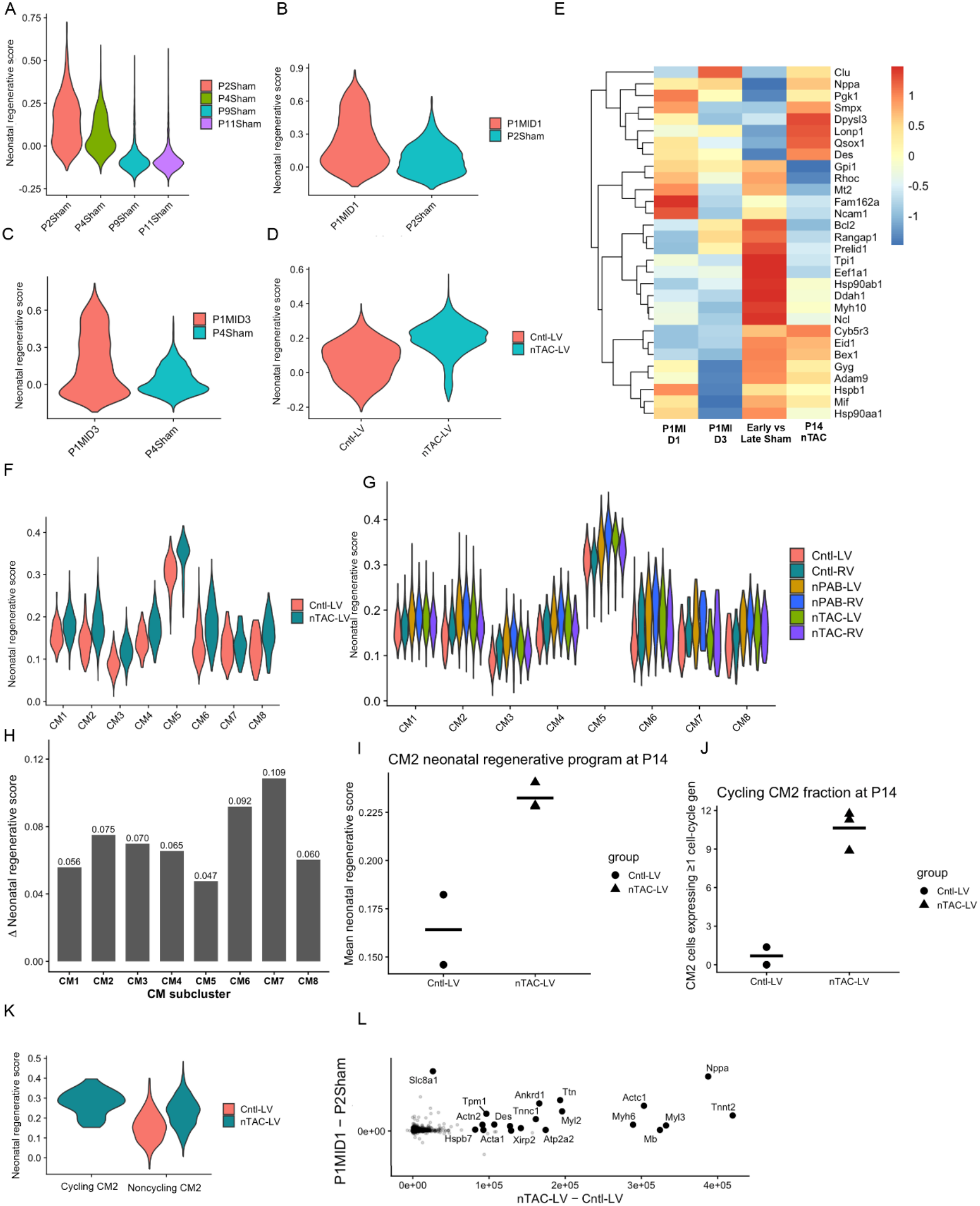
A neonatal regenerative transcriptional signature is retained in CM after nTAC. **A)** Neonatal regenerative signature scores in CM from P2, P4, P9 and P11 sham hearts, showing a progressive decline with postnatal age. **B, C)** Regenerative signature scores in CM following neonatal myocardial infarction at P1 compared with age-matched sham controls. **D)** Regenerative signature scores in LV CM from control and nTAC hearts at P14. **E)** Heatmap of representative genes contributing to the regenerative program across P1 MI, age-matched sham and P14 nTAC conditions. **F)** Regenerative signature scores across CM1–CM8 in control and nTAC LV CM. **G)** Distribution of regenerative signature scores across CM subpopulations and experimental groups in both ventricles. **H)** Difference in regenerative signature score between nTAC-LV and control-LV for each CM subpopulation. **I)** Mean neonatal regenerative score in P14 control-LV and nTAC-LV samples. **J)** Fraction of cycling CM2 CM at P14 in control-LV and nTAC-LV hearts. **K)** Regenerative signature scores in cycling and non-cycling CM from control and nTAC LV. **L)** Comparison of transcriptional changes induced by nTAC at P14 with those observed following P1 MI, highlighting concordantly regulated CM genes.

**Supplementary Figure 3.**
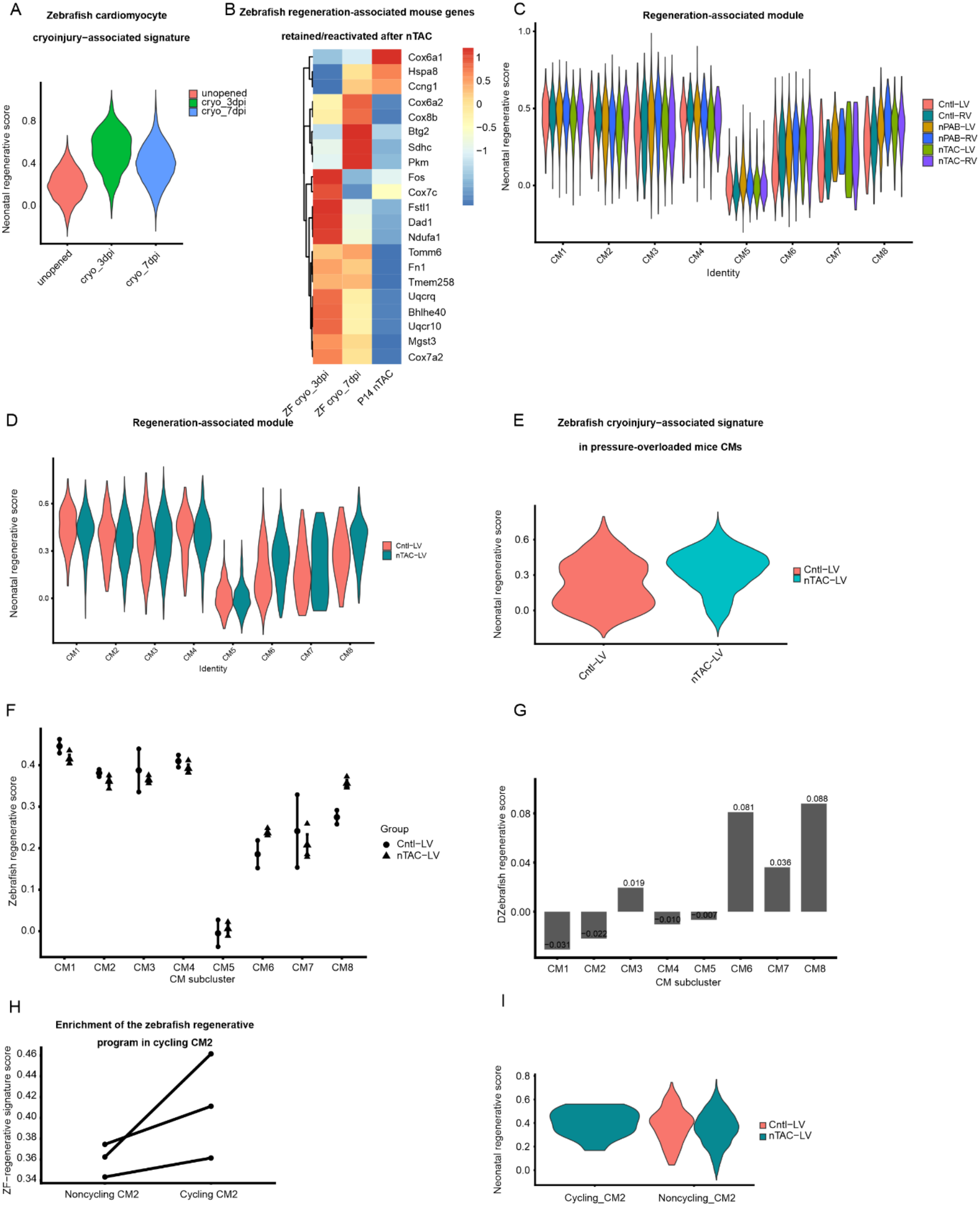
Conservation of zebrafish RSG in mouse CM following neonatal pressure overload. **A)** Violin plots showing enrichment scores of a Z-RSG in CM from uninjured zebrafish hearts and at 3 and 7 dpi. **B)** Heatmap showing log2 fold changes of 21 orthologous genes significantly upregulated in zebrafish CM at both 3 and 7 dpi and in mouse LV CM at P14 following nTAC. **C)** Violin plots showing the distribution of Z-RSG scores across mouse CM subclusters. **D)** Violin plots comparing Z-RSG scores across CM subclusters between control and nTAC hearts. **E)** Violin plots comparing Z-RSG scores in LV CM from control and nTAC. **F)** Distribution of Z-RSG scores across mouse CM subclusters in control and nTAC-LV hearts, highlighting heterogeneity in regenerative program enrichment. **G)** Differences in mean Z-RSG scores between nTAC-LV and Cntl-LV across CM subclusters. **H)** Paired comparison of zebrafish RSG scores between cycling and noncycling CM2 populations in individual nTAC-LV hearts. **I)** Violin plots comparing Z-RSG scores between cycling and noncycling CM2 populations in control and nTAC-LV hearts.

**Supplementary Figure 4.**
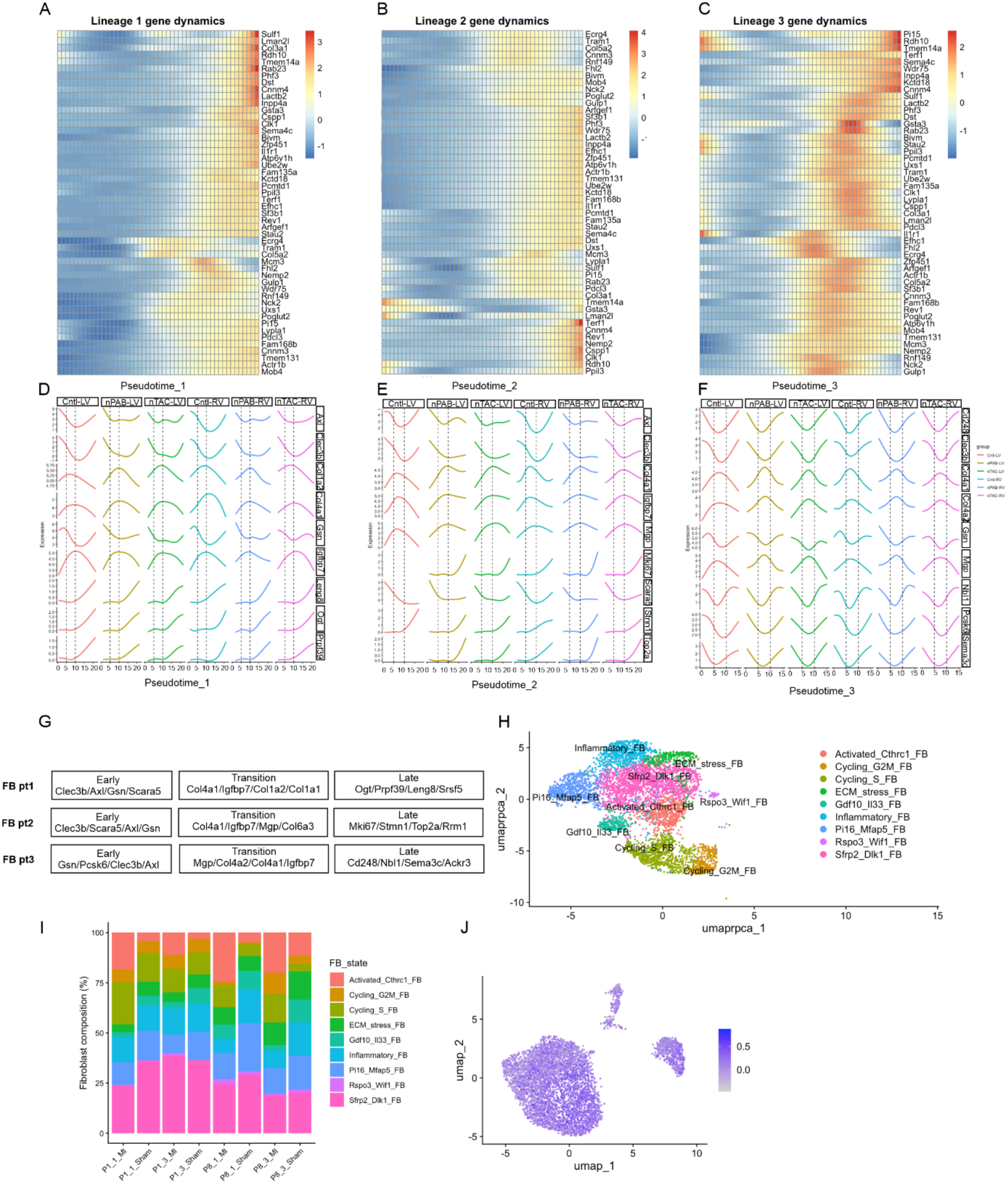
Gene-expression dynamics define distinct FB lineages after neonatal pressure overload and reveals FB-state similarities between neonatal MI and pressure overload. **A–C)** Heatmaps showing genes dynamically regulated along FB lineages 1–3, respectively, ordered by pt. D–F) Pt-dependent expression of representative lineage-associated genes across control, nPAB and nTAC groups in the LV and RV for lineages 1–3, respectively. Dashed vertical lines indicate transitions between transcriptional states along pt. **G)** Schematic summary of early, transitional and late transcriptional states along FB lineages 1–3, highlighting representative marker genes associated with each stage. **H)** UMAP of FB states identified in the neonatal MI dataset. **I)** Relative composition of MI-associated FB states across P1 and P8 MI and sham samples. **J)** Projection of the MI-derived FB signature score onto FB from the pressure-overload dataset.

**Supplementary Figure 5.**
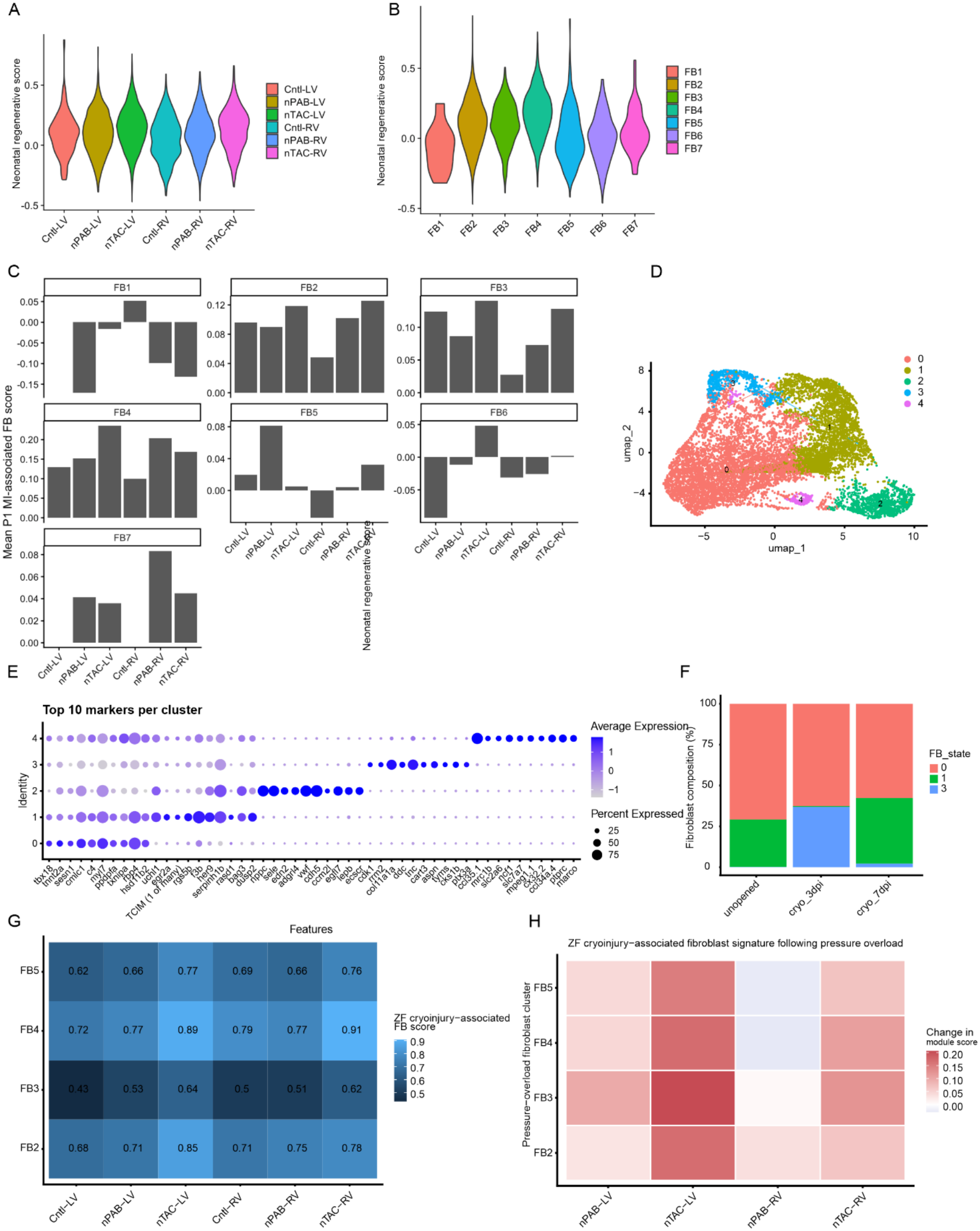
Cross-dataset comparison reveals FB-state similarities between neonatal mouse MI, zebrafish MI and neonatal mouse pressure overload. **A)** Distribution of the MI-associated FB signature score across groups. B) Distribution of the MI RSG score across FB1–FB7. C) Mean MI-associated FB RSG score for each FB subpopulation across groups. D) UMAP visualization of zebrafish cardiac FB subpopulations. E) Dot plot showing the expression of selected FB markers across zebrafish clusters. Dot size indicates the percentage of cells expressing each gene, and color represents scaled average expression. F) Relative proportions of the three retained zebrafish FB populations in uninjured hearts and at 3 and 7 dpi. G) Heatmap showing mean Z-RSG scores across mouse FB subpopulations FB2–FB5 in control and pressure-overloaded LV and RV. H) Heatmap showing changes in Z-RSG scores in mouse FB2–FB5 following nTAC or nPAB, calculated relative to the corresponding ventricle-matched controls.

**Supplementary Figure 6.**
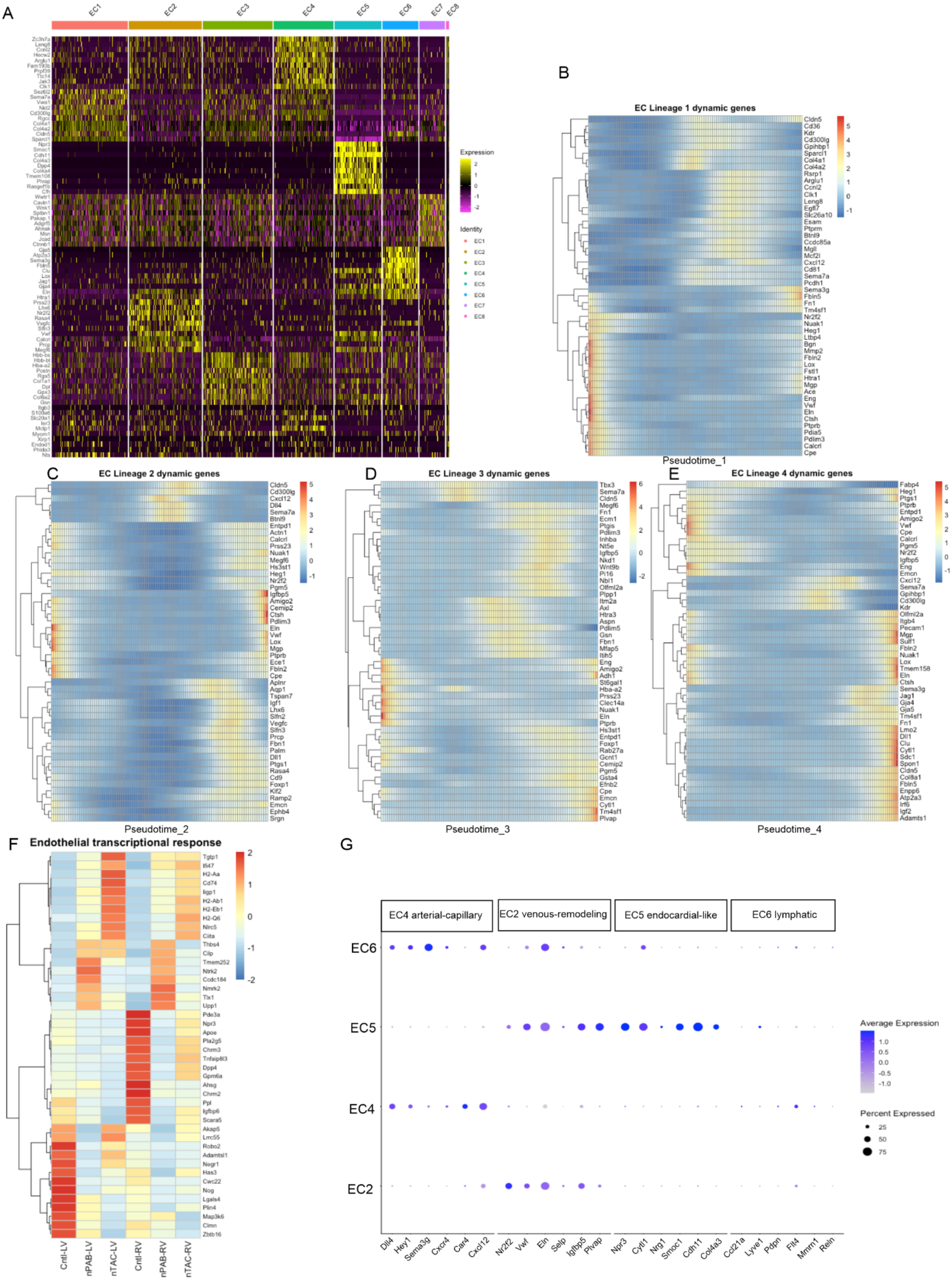
EC transcriptional heterogeneity and lineage-specific gene dynamics after neonatal pressure overload. **A)** Heatmap showing expression of representative marker genes across EC subpopulations EC1–EC8. **B–E)** Heatmaps of genes dynamically regulated along EC lineages 1–4, respectively, ordered along pt. **F)** Heatmap summarizing the EC transcriptional response across control, nPAB and nTAC groups in the LV and RV. **G)** Dot plot showing expression of RSG with selected EC states, including arterial-capillary, venous-remodeling, endocardial-like and lymphatic populations. Dot size indicates the percentage of cells expressing each gene and color intensity indicates average expression.

**Supplementary Figure 7.**
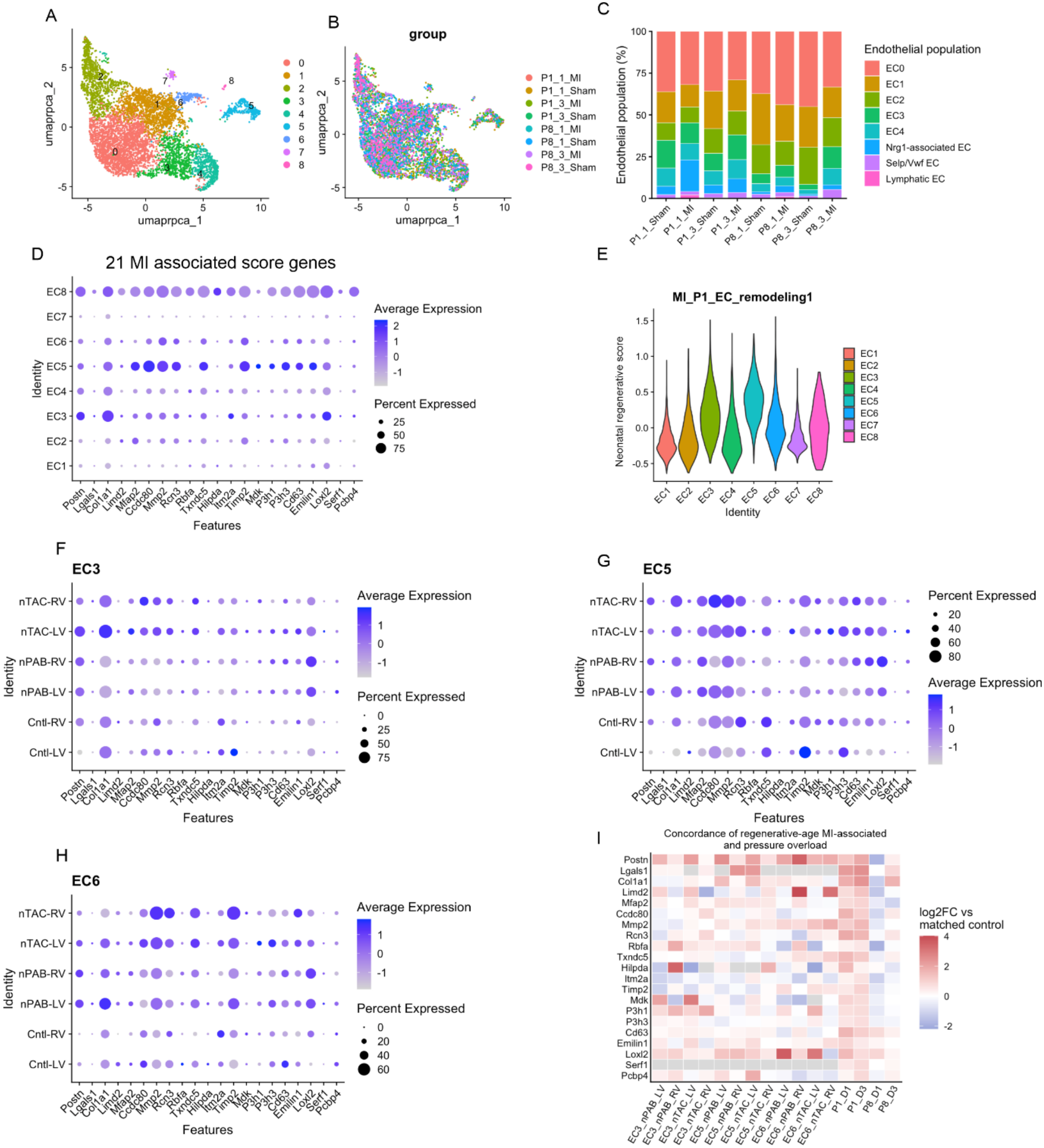
EC states after neonatal pressure overload recapitulate regenerative MI-associated programs. **A, B)** UMAP visualization of EC from the neonatal MI dataset, colored by EC subpopulation (A) or experimental group (B). **C)** Relative abundance of EC subpopulations across P1 and P8 MI and sham hearts. **D)** Dot plot showing expression of 21 MI-associated EC genes across EC1–EC8; dot size indicates the percentage of cells expressing each gene and color intensity indicates average expression. **E)** Distribution of the P1 MI-associated EC remodeling score across EC subpopulations. **F–H)** Expression of the 21 MI-associated genes across experimental groups and ventricles within EC3 (F), EC5 (G) and EC6 (H) of the pressure-overload dataset. **I)** Heatmap comparing differential expression of the MI-associated genes in EC3, EC5 and EC6 after nTAC or nPAB with corresponding changes observed after neonatal MI, illustrating concordant regenerative EC responses across injury models.

**Supplementary Figure 8.**
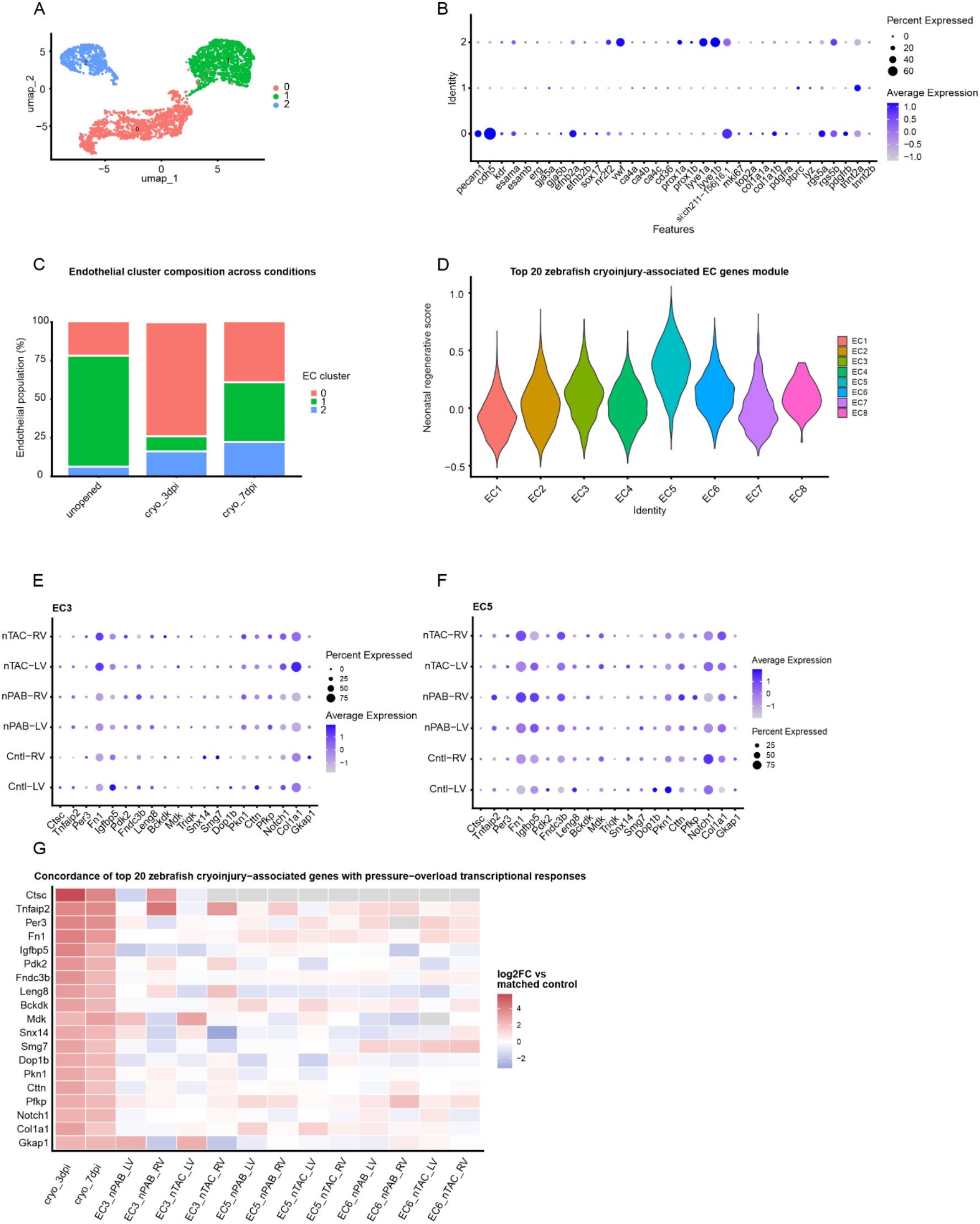
Cross-species comparison identifies shared EC RSG between regenerating zebrafish and neonatal pressure-overloaded mice. **A)** UMAP visualization of zebrafish cardiac EC subpopulations in zebrafish. **B)** Dot plot showing the expression of vascular, arterial, venous, capillary, lymphatic and proliferation-associated markers across zebrafish EC subpopulations. Dot size indicates the percentage of cells expressing each gene, and color represents scaled average expression. **C)** Relative proportions of zebrafish EC subpopulations in uninjured hearts and at 3 and 7 dpi, illustrating injury-associated changes in EC composition. **D)** Violin plots showing the distribution of Z-RSG scores across eight mouse EC subpopulations at P14. **E, F)** Dot plots showing the expression of 20 EC Z-RSG in mouse EC3 (E) and EC5 (F) across control and pressure-overload conditions. Dot size indicates the percentage of expressing cells, and color represents scaled average expression. **G)** Heatmap comparing log2 fold changes of selected EC Z-RSG at 3 and 7 dpi with their orthologous transcriptional responses in mouse EC3, EC5 and EC6 following nTAC or nPAB.

**Supplementary Figure 9.**
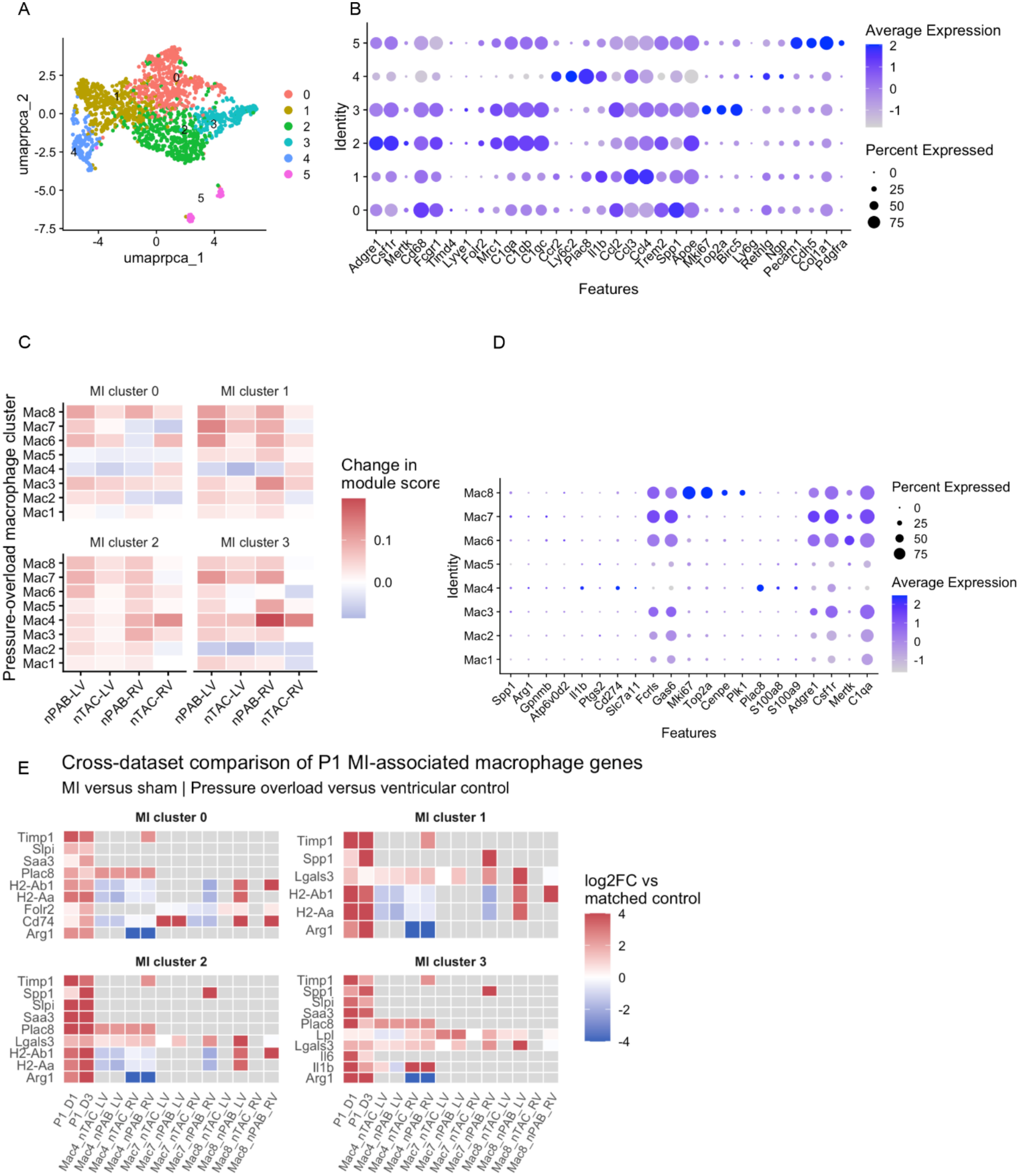
Mac states after neonatal pressure overload show transcriptional similarities to Mac programs associated with regenerative MI. **A)** UMAP visualization of Mac subpopulations identified in the neonatal MI dataset. B) Dot plot showing expression of representative marker genes across MI-associated Mac clusters; dot size indicates the percentage of cells expressing each gene and color intensity indicates average expression. C) Changes in module scores for MI-associated Mac programs across Mac1–Mac8 in nPAB and nTAC compared with the corresponding ventricular controls. D) Expression of representative Mac-state genes across Mac1–Mac8 in the pressure-overload dataset. E) Cross-dataset comparison of P1 MI-associated Mac genes, showing log2 fold changes after MI relative to sham and after pressure overload relative to the corresponding ventricular control.

**Supplementary Figure 10.**
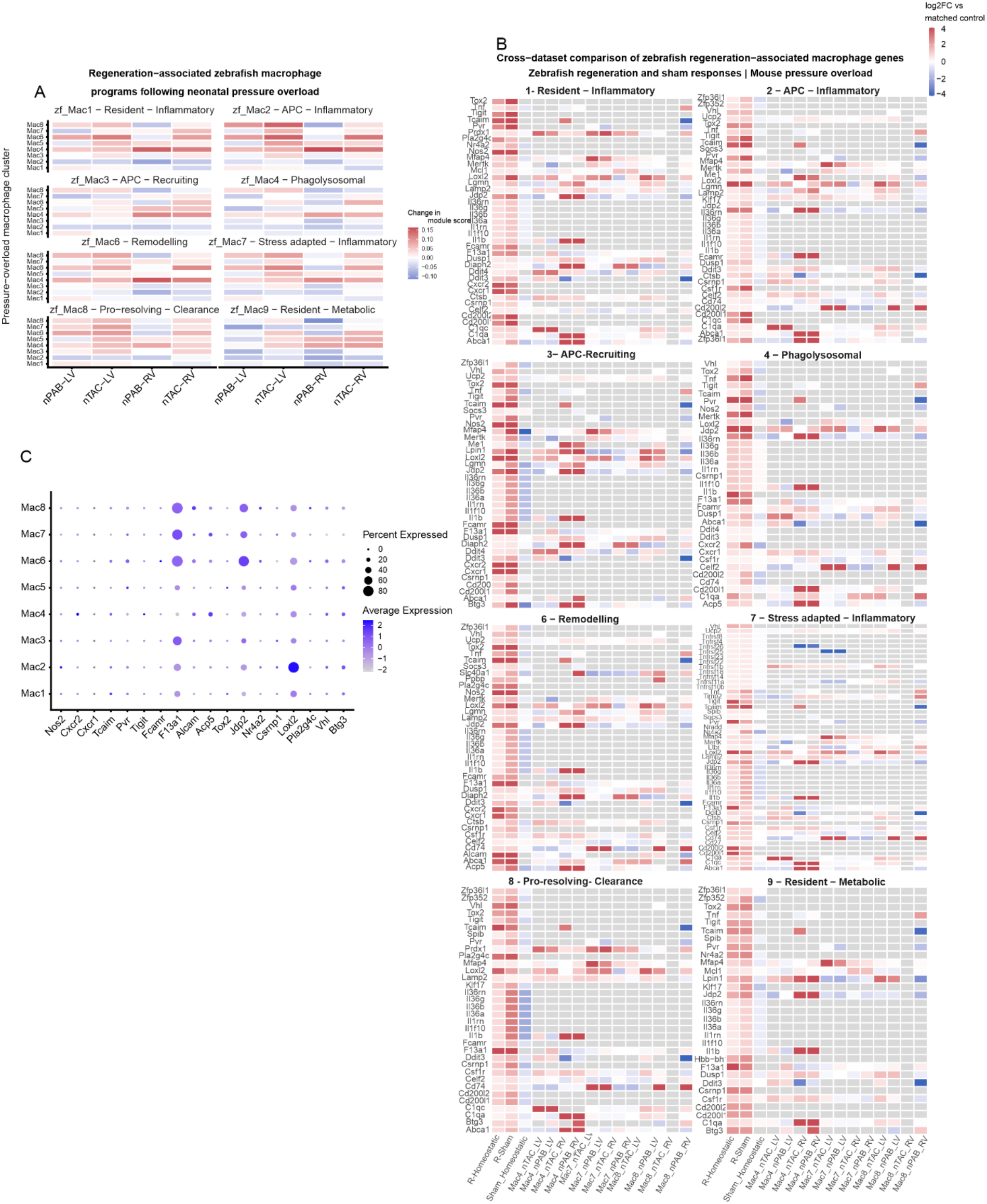
Cross-species comparison identifies shared Mac injury-associated transcriptional programs between regenerating zebrafish and neonatal pressure-overloaded mice. **A)** Heatmap showing changes in zebrafish-derived regeneration-associated Mac signature scores across eight mouse Mac populations (Mac1–Mac8) following nTAC and nPAB. B) Heatmaps comparing the expression of mouse orthologs of zebrafish regeneration-associated Mac genes across mouse Mac subpopulations following neonatal pressure overload. Expression changes are presented as log2 fold changes relative to matched controls, alongside zebrafish regenerative and sham responses. Red and blue indicate upregulation and downregulation, respectively; grey indicates unavailable or non-comparable values. C) Dot plot showing the expression of selected regeneration- and injury-associated genes across the eight mouse Mac subpopulations. Dot size represents the percentage of cells expressing each gene, while colour indicates scaled average expression.

## Notes

### Competing Interest Statement

The authors have declared no competing interest.

